# 16S rRNA gene sequencing for high-resolution and broad-coverage profiling of prokaryotic diversity

**DOI:** 10.64898/2026.12.09.772476

**Authors:** Ibuki Hayashi, Hiroaki Fujita, Hiroki Akimoto, Changbu Wu, Masaya Fujino, Akifumi Murata, Kyota Inoue, Mikihito Noguchi, Takuya Kageyama, Toshihiko Katoh, Takane Katayama, Hirokazu Toju

## Abstract

**Background:** DNA metabarcoding (amplicon sequencing) of the 16S rRNA gene has been widely used as a standard tool in microbiome research. However, commonly used PCR primer pairs vary in their coverage of poorly characterized “microbial dark matter” taxa. Moreover, the information obtainable from 16S rRNA gene sequencing has been constrained by the amplicon lengths compatible with short-read sequencing platforms.

**Results:** By integrating 16S rRNA gene sequence information from the SILVA database, we redesigned metabarcoding PCR primers to improve taxonomic coverage of poorly characterized microbial taxa, including the bacterial phylum *Minisyncoccota* and archaeal lineages within *Nanobdellati*. We then systematically evaluated previously published and newly designed primers through an *in silico* analysis of 365,137 eligible SILVA sequences. We further conducted amplicon sequencing experiments comparing approaches targeting the V4–V5 region (ca. 400 bp) with those targeting the V4–V8 region (ca. 900 bp) using the Illumina MiSeq i100 platform. This experimental evaluation, based on mock communities and samples representing animal-associated, plant-associated, terrestrial, and aquatic microbiomes, revealed trade-offs associated with primer selection and amplicon length. Whereas V4–V5 sequencing generally yielded higher taxonomic richness, V4–V8 sequencing improved genus-level taxonomic assignment and phylogenetic resolution.

**Conclusions:** This study provides a systematic evaluation of 16S rRNA amplicon sequencing approaches, highlighting the benefits and limitations of improved primer coverage and extended amplicon lengths for profiling prokaryotic diversity. The methodological insights provide a basis for selecting appropriate primers and target regions to investigate microbiome diversity and ecological dynamics across medical, agricultural, environmental, and industrial systems.

## BACKGROUND

Exploring the diversity of bacteria and archaea is a fundamental step toward understanding the dynamics of complex biological systems [1–4]. An increasing number of studies on human-, mouse-, and fish-associated microbiomes have shown that gut microbes are indicators, and often key determinants, of host health and physiology [5–8]. Likewise, microbes in the rhizosphere and phyllosphere of plants affect host survival and growth both positively and negatively by promoting the acquisition of soil nutrients, activating plant immune systems, or exerting pathogenic effects [9–11]. Microbes in soil drive carbon and nitrogen cycling in terrestrial ecosystems and hence are essential for sustainable agricultural production and the restoration of forest and grassland ecosystems [3,12,13]. In aquatic environments, bacteria and archaea are major drivers of material cycles and biogeochemical processes, providing pivotal ecosystem functions in both natural and industrial systems [14–16]. Consequently, profiling the diversity and community compositions of prokaryotes provides a crucial basis for understanding and managing the dynamics and functioning of diverse medical, agricultural, environmental, and industrial systems [17–19]. In this respect, DNA metabarcoding (or amplicon sequencing), which enables high-throughput and cost-effective inventories of bacteria and archaea irrespective of their culturability, has become an indispensable research tool in both basic and applied microbiology [20,21].

Despite its broad utility, the performance of DNA metabarcoding strongly depends on the choice of target region and primer set [22,23]. Appropriate selection of these components is therefore crucial for unbiased and comprehensive profiling of microbial communities [24–26]. For example, the V1–V2 region of the 16S rRNA gene has been widely used in studies targeting human gut bacteria [27,28]. However, primers targeting this region do not cover broad prokaryotic diversity because of substantial nucleotide differences between *Bacteria* and *Archaea* even at highly conserved flanking positions, limiting their application to environmental samples containing diverse archaeal taxa [22,25,26]. In contrast, some primer pairs targeting the V4 or V4–V5 region cover a broad taxonomic range of *Bacteria* and *Archaea* and have been used in large-scale environmental microbiome projects such as the Earth Microbiome Project [21,24,25,29]. In addition to taxonomic coverage across bacterial and archaeal taxa, the performance of prokaryotic primer pairs is evaluated based on their ability to avoid amplification of non-target DNA sequences [30–33]. In analyses of animal and plant samples, for example, sequencing reads can be dominated by host mitochondrial and/or chloroplast sequences because of the alphaproteobacterial and cyanobacterial origins of these organelles, thereby hampering comprehensive profiling of microbiomes [34,35]. Mismatches with such non-target sequences are therefore another important criterion in the design of primers for host-associated microbiome analyses [30,32,33]. Furthermore, the ability to amplify poorly characterized bacterial and archaeal taxa needs to be considered when DNA metabarcoding is used to improve our understanding of ecosystem processes [25,36,37]. Primer coverage for the bacterial phylum *Minisyncoccota*, previously referred to as the Candidate Phyla Radiation (CPR), is of particular interest because this major component of “microbial dark matter” represents a substantial fraction of bacterial phylogenetic diversity and includes numerous ectosymbiotic or ectoparasitic lineages dependent on bacteria and archaea, potentially exerting top-down effects on microbiome dynamics and ecosystem processes [38–40]. Given these diverse demands in microbiological studies, continued efforts to improve metabarcoding primers are crucial.

In addition to taxonomic coverage across *Bacteria* and *Archaea* and selectivity for prokaryotic sequences, the length of the amplified region is a primary consideration in the development of DNA metabarcoding frameworks [41]. Many current microbiome studies use Illumina 2 × 300-bp paired-end sequencing, which generally targets regions up to ca. 500 bp when at least a 50-bp overlap is used for merging forward and reverse reads [23,24]. In practice, ca. 300-bp and ca. 400-bp amplicons encompassing the V4 and V4–V5 regions, respectively, are among the main targets of prokaryotic DNA metabarcoding because extending amplicon length substantially beyond the V4–V5 region is difficult owing to the limited availability of highly conserved nucleotide sites suitable for primer design within the 16S rRNA gene [24,29]. Although 300- to 400-bp amplicons provide useful overviews of microbial diversity, the resulting sequence information is often insufficient for species- or strain-level taxonomic identification and robust phylogenetic reconstruction [41,42]. To overcome these limitations, metabarcoding protocols targeting nearly the entire 1.5-kb region of the 16S rRNA gene have been developed using PacBio and Oxford Nanopore sequencing platforms [42]. Although recent advances in long-read sequencing have substantially improved throughput and accuracy, the relative costs and scalability of PacBio, Oxford Nanopore, and Illumina amplicon sequencing depend on instrument configuration, library preparation, sequencing depth, and the number of samples analyzed [43–45]. These trade-offs between short-read and long-read sequencing can now be alleviated, at least in part, by recent advances in short-read sequencing technologies [46]. Specifically, 2 × 500-bp sequencing with the Illumina MiSeq i100 extends the accessible length of metabarcoding regions, potentially allowing amplicons of up to ca. 900 bp with a 50-bp overlap between forward and reverse reads (see [46] for the application of 2 × 500-bp sequencing platform for fungal ITS-marker analyses). This extended read length is expected to improve the resolution of taxonomic assignment and provide a more reliable basis for phylogenetic analyses [41,42,47]. Nonetheless, thoroughly evaluating primers that combine broad taxonomic coverage with high selectivity for prokaryotic sequences remains a major challenge [25,42].

In this study, we evaluated previously published and newly designed 16S rRNA gene primers for profiling prokaryotic diversity, focusing on taxonomic coverage, off-target amplification, and resolution in taxonomic identification and phylogenetic reconstruction. Based on an *in silico* analysis of the SILVA 16S rRNA gene sequence database [48,49], we compared overall taxonomic coverage across *Bacteria* and *Archaea* as well as phylum-level coverage, with particular attention to *Minisyncoccota*. We then experimentally evaluated primer performance by sequencing mock communities and samples representing animal-associated, plant-associated, terrestrial, and aquatic microbiomes using the Illumina MiSeq i100 platform. This experimental analysis enabled direct comparisons of prokaryotic diversity profiles and off-target amplification among published and newly designed primers. We further examined the extent to which sequencing of the ca. 900-bp V4–V8 region could improve phylogenetic reconstruction compared with sequencing of shorter 16S rRNA gene fragments. Overall, this study provides a systematic evaluation of 16S rRNA amplicon sequencing approaches, highlighting their strengths and limitations for profiling microbiomes across medical, agricultural, environmental, and industrial systems. Although experimentally evaluated on the Illumina MiSeq i100 platform, the primer pairs targeting the V4–V8 region could also be adapted for use with PacBio and Oxford Nanopore sequencing technologies.

## MATERIALS AND METHODS

### Primer design

To design new metabarcoding primers with broad coverage across *Bacteria* and *Archaea*, we used the 16S rRNA gene sequences of the SILVA release 144 SSU Ref NR 99 dataset [48,49] (https://www.arb-silva.de/). Up to three representative sequences were selected for each phylum based on the following quality-ranking criteria. Because the aim of this study is to develop new primer pairs targeting a ca. 900-bp region of the 16S rRNA gene, sequences 1,425–1,700 nt long were prioritized. In addition, sequences without non-ACGT characters and those having an informative binomial organism label consistent with the SILVA genus assignment were selectively retrieved. Records labelled as uncultured organisms, clones, metagenomic sequences, or incompletely identified taxa were assigned lower priority but were retained when fewer than three higher-priority records were available for a phylum. This filtering yielded 337 representative sequences from 113 phyla. The representative sequences were aligned using MAFFT v7.490 [50] with the FFT-NS-1 strategy. Published and candidate primer sequences were converted to the reference-strand orientation and added to the reference alignment as short fragments. The resulting alignment was visually inspected to identify conserved candidate primer-binding sites (Data S1). Visual inspection identified a conserved region between the V3 and V4 regions corresponding to the binding sites of the widely used 515F and 515F-Y forward primers [24,29,51] (Fig. 1). When mapped to *Escherichia coli* 16S rRNA reference sequences (J01859.1 and J01695.2), the 515F-Y/806rB and 515F-Y/926R primer pairs produced predicted primer-inclusive amplicons of 292 and 412 bp, respectively, targeting the V4 and V4–V5 regions (Fig. 2). Therefore, while evaluating and redesigning 515F-family primers [25], we explored downstream reverse primers to obtain longer amplicons, including approximately 900-bp amplicons (Figs. 1–2).

**Fig. 1.**
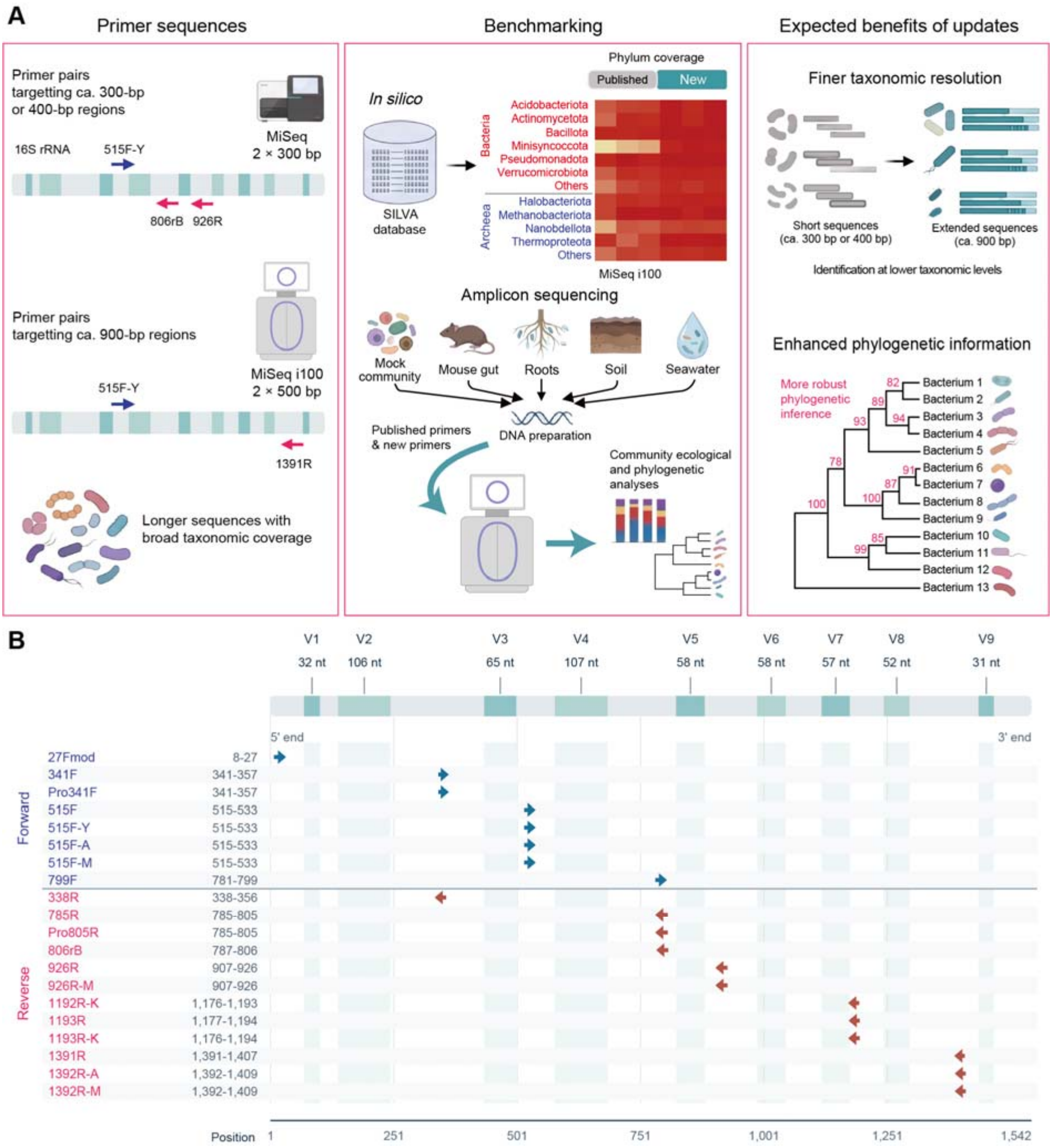
16S rRNA gene primers. **A** Workflow of primer evaluation. Whereas primer pairs amplifying regions shorter than 500 bp within the 16S rRNA gene have been widely used in previous amplicon sequencing studies, primer pairs targeting a ca. 900-bp region were explored to take advantage of the recent extension to 2 × 500-bp paired-end sequencing (left panel). The taxonomic coverage of published and newly designed primer pairs was then evaluated by an *in silico* analysis of the SILVA database and an experimental analysis using mock communities and samples representing animal-associated, plant-associated, terrestrial, and aquatic microbiome types (middle panel). The updated amplicon sequencing platform is expected to provide finer taxonomic resolution and a more robust basis for phylogenetic reconstruction than previous platforms (right panel). **B** Primer positions. The forward and reverse primers examined in the *in silico* analysis are shown on the 16S rRNA gene map, which also indicates the positions of the hypervariable regions (V1–V9). The *Escherichia coli* 16S rRNA gene sequence (J01695.2) was used as the reference for positional coordinates. Some of the illustrations used in panel A were created in BioRender (Toju, H. (2026) https://BioRender.com/efeg5py).

**Fig. 2.**
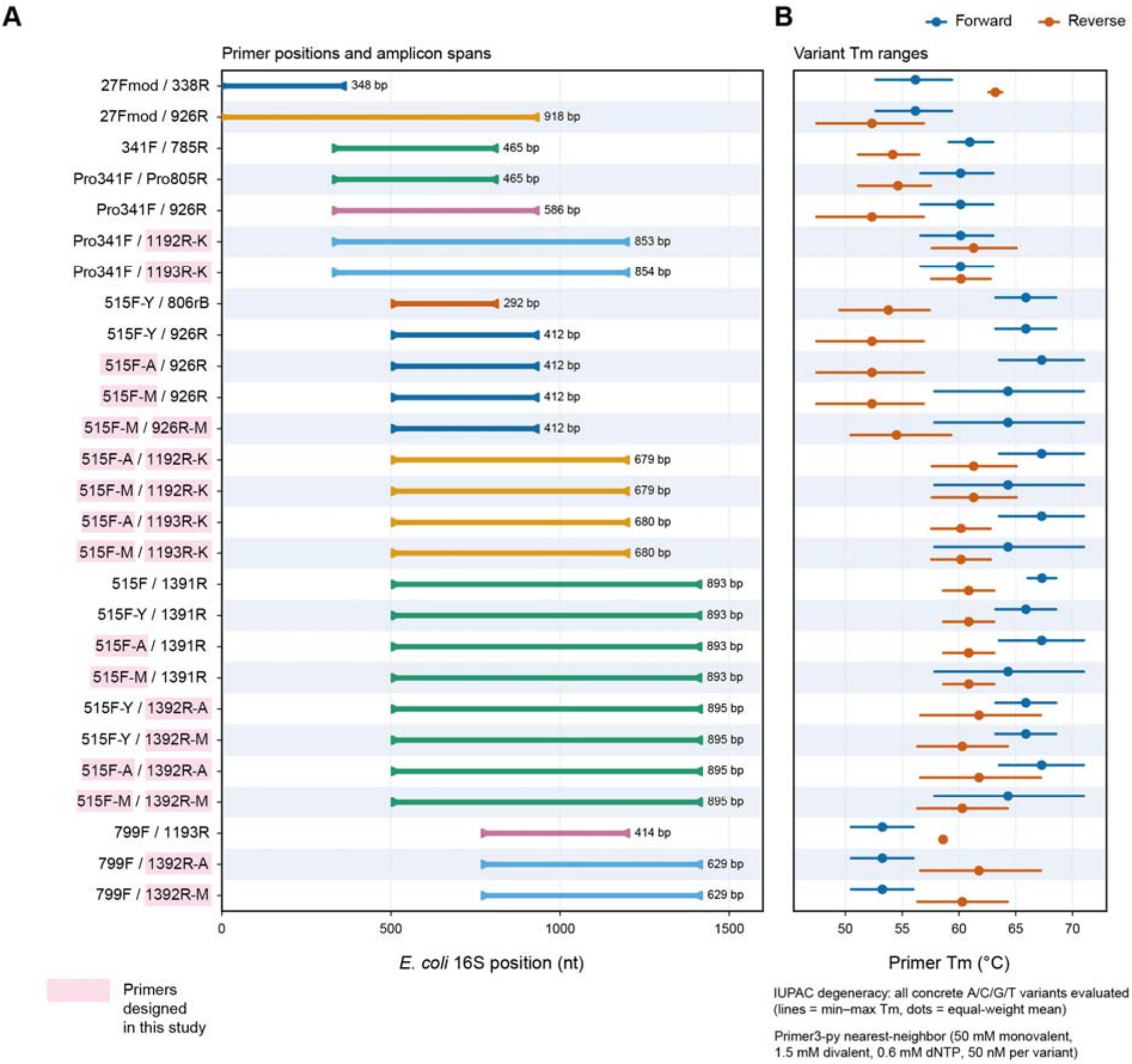
Basic properties of the primer pairs examined. **A** Amplicon length. For each pair of forward and reverse primers, the expected amplicon length was calculated based on the *E. coli* reference sequence. Primers designed in this study are highlighted. **B** Melting temperatures. Melting temperatures were calculated using Primer3-py v2.3.0 after expanding each degenerate primer into all possible nondegenerate A/C/G/T variants. The minimum, mean, and maximum Tm values across variants are shown separately for the forward and reverse primers.

For both published and newly designed primers (Table 1), melting temperatures and secondary-structure properties were calculated using Primer3-py v2.3.0 [52]. Degenerate primer sequences were exhaustively expanded into all possible nondegenerate A/C/G/T variants. The melting temperature (*T_m_*) of each variant was calculated using primer3.calc_tm with the SantaLucia nearest-neighbor model and SantaLucia salt correction [53] under the following conditions: 50 mM monovalent cations, 1.5 mM divalent cations, 0.6 mM dNTPs, and an oligonucleotide concentration of 50 nM per concrete variant. The minimum, unweighted arithmetic mean, and maximum *T_m_* values across all variants were recorded separately for each forward and reverse primer to characterize their *T_m_* distributions and assess the compatibility of their *T_m_* ranges within each primer pair. Potential hairpin formation by each primer variant was evaluated using primer3.calc_hairpin. Likewise, potential dimerization within each forward- or reverse-primer pool was evaluated for all unique variant combinations, including identical-variant combinations, using primer3.calc_homodimer for identical variants and primer3.calc_heterodimer for distinct variants. Forward–reverse heterodimerization was evaluated for every forward-by-reverse variant combination using primer3.calc_heterodimer. Hairpin and dimer free energies were calculated at 37 °C with a maximum loop size of 30 nt under the same ion, dNTP, and oligonucleotide-concentration conditions.

**Table 1.**
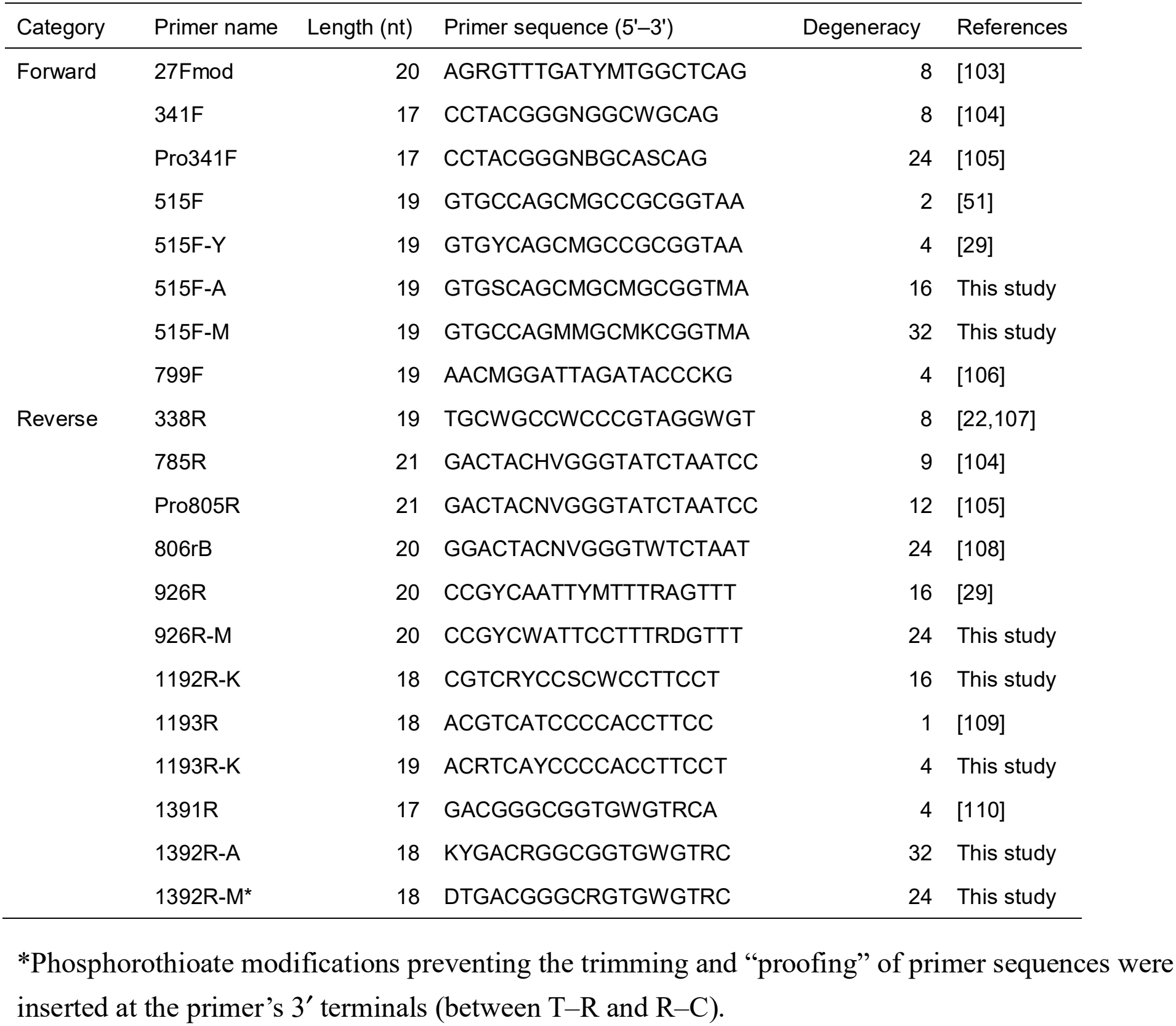
Primers examined in this study. The name, nucleotide length, and sequences of the primers are shown with their references.

### *In silico* benchmark analysis

The taxonomic coverage of primer pairs was assessed *in silico* using the SILVA database [48,49]. Of the 905,628 records in the dataset, records not assigned to *Bacteria* or *Archaea*, as well as those annotated as mitochondrial or chloroplast sequences, were excluded. The remaining records were retained if they had an ungapped sequence length of at least 1,425 nt and a proportion of non-ACGT characters of ≤2%: sequences shorter than this threshold can lack the 5′ or 3′ terminals of the 16S rRNA gene. This filtering yielded 365,137 eligible prokaryotic 16S rRNA sequences (Fig. S1), comprising 353,999 bacterial and 11,138 archaeal sequences. For each of the 27 primer pairs examined (Data S2), forward- and reverse-primer binding sites were searched for in the eligible reference sequences using newly developed Python v3.9.6 scripts (Zenodo accession: https://zenodo.org/records/24914040). A reference sequence was considered covered if all of the following criteria were met: (i) both forward- and reverse-primer binding sites were present in the expected orientation; (ii) each primer-binding site contained no more than the specified number of substitution mismatches (see below); and (iii) no mismatches were present within the three 3′-terminal positions of either primer under IUPAC matching. Non-ACGT characters in reference sequences were conservatively treated as mismatches at primer-binding sites. Taxonomic coverage was calculated separately at mismatch thresholds of 0, ≤1, and ≤2 mismatches per primer. For each domain (*Bacteria* and *Archaea*) and each prokaryotic phylum, coverage was calculated as the number of eligible reference sequences satisfying all the above criteria divided by the total number of eligible reference sequences assigned to that taxon. Both primer-inclusive amplicon lengths and amplicon lengths excluding primer sequences were calculated for each covered reference sequence at the ≤1-mismatch-per-primer setting.

To examine the potential presence of prokaryotes with substantially long 16S rRNA genes, we performed an additional analysis using the SILVA database. Insertion of group-I intron sequences [38,54,55], for example, can substantially increase the length of 16S rRNA genes [56], potentially rendering the corresponding prokaryotic taxa undetectable by paired-end sequencing. To take into account this potential reduction in taxonomic coverage caused by intron insertion, we examined the presence of group-I and group-II intron sequences in eligible bacterial and archaeal 16S rRNA sequences using Infernal v1.1.5 [57] with the Intron_gpI (RF00028) and Intron_gpII (RF00029) models from Rfam v15.1 [58], and summarized the results for each phylum.

To evaluate selectivity for bacterial and archaeal sequences in analyses of animal- and plant-associated microbiomes, we performed an additional analysis targeting mitochondrial and chloroplast sequences. Of the 905,628 records in the SILVA dataset, 15,874 mitochondrial and 21,709 chloroplast sequences were used in this *in silico* analysis. As in the taxonomic coverage analysis of *Bacteria* and *Archaea*, off-target coverage was calculated separately at mismatch thresholds of 0, ≤1, and ≤2 mismatches per primer.

### Experimental evaluation across diverse sample types

In addition to the *in silico* analysis of taxonomic coverage, we experimentally evaluated the performance of selected primer pairs. Based on the results of the *in silico* analysis, we selected the pairs of the previously published primers 515F-Y/926R [24,29] and 515F-Y/1391R [29,32] as primer pairs with high taxonomic coverage targeting the V4–V5 region (ca. 400 bp) and the V4–V8 region (ca. 900 bp), respectively. For comparison with these published primer pairs, we examined the performance of newly designed primers. For the V4–V5 region, we selected the primer pair 515F-M/926R-M, aiming improved taxonomic coverage for *Minisyncoccota*. For the V4–V8 region, we examined the combination of the published forward primer 515F-Y and 1392R-M. We excluded the newly designed primer pair 515F-M/1392R-M from the experimental comparison because repeated preliminary sequencing runs using this high-degeneracy V4–V8 primer pair consistently yielded low-quality sequencing data.

We first compared the diversity and compositions of amplified prokaryotic sequences using two standard mock community DNA samples: a publicly available mock community consisting of DNA from 15 bacterial species [DNA-Mock-002; National Institute of Technology and Evaluation (NITE), Kisarazu] and a commercially available mock community containing DNA from eight bacterial species and two yeast (i.e., non-target) species (ZymoBIOMICS Microbial Community DNA Standard, D6305; Zymo Research Corp., Irvine) (Table S1).

We then extended the comparative analysis to various types of microbiome samples obtained in previous studies or newly collected in the present study (Table S1). In total, eight samples representing animal-associated, plant-associated, terrestrial, and aquatic microbiomes were examined: two mouse fecal samples from an experimental study of mouse gut microbiomes [59], a *Rhododendron* leaf sample, an *Acer* root sample, a cool-temperate forest soil sample, a soybean field soil sample, a coastal seawater sample, and a rice paddy water sample. Detailed information on these samples, including sample origins and DNA extraction methods, is provided in Table S1.

The ten DNA samples, including the two mock community samples, were subjected to PCR in three technical replicates using each of the four primer pairs, 515F-Y/926R, 515F-M/926R-M, 515F-Y/1391R, and 515F-Y/1392R-M (Table 1). PCR was performed using KOD ONE PCR Master Mix (TOYOBO, Osaka), together with two types of negative controls: a DNA extraction buffer control (AE buffer; QIAGEN, Hilden) and a PCR master-mix control. Because the use of the reverse primer 1392R-M with the proofreading DNA polymerase resulted in a high frequency of off-target amplification in preliminary sequencing runs, phosphorothioate modifications preventing the trimming and “proofing” of primer sequences (i.e., primer editing) [60,61] were inserted at the primer’s 3′ terminals (Table 1). The thermal cycling conditions after an initial 2Omin denaturation at 98 °C consisted of 32 cycles of denaturation at 98 °C for 10 seconds, annealing at a primer-pair-specific temperature (515F-Y/926R, 50 °C; 515F-M/926R-M, 50 °C; 515F-Y/1391R, 60 °C; 515F-Y/1392R-M, 60 °C; Fig. 2B) for 10 seconds, and extension at 68 °C for 30 seconds, followed by a final extension at 68 °C for 2 minutes. Primer concentrations were adjusted according to the level of degeneracy of each primer sequence (Data S3). The ramp rate during thermal cycling was set to 1 °C/sec to reduce the generation of chimeric sequences [62].

The resulting PCR products were then subjected to an additional PCR step to add Illumina sequencing adaptors, sequencing primer-binding regions, and 10-mer sample-identification indexes at both ends of the amplicons (unique dual indexes), as detailed in Data S3. Residual primers from the first PCR were digested using diluted ExoSAP-IT PCR Product Cleanup Reagent (Thermo Fisher Scientific, Waltham). Specifically, for each sample, 7.5 µL of the first PCR product was mixed with 3 µL of a 1:40 dilution of ExoSAP-IT and incubated at 37 °C for 10 min, followed by heat inactivation of the enzymes at 80 °C for 1 min. In the second PCR, the thermal cycling conditions after an initial 2Omin denaturation at 98°C consisted of 8 cycles of 98 °C for 10 seconds, annealing at a primer-pair-specific temperature (515F-Y/926R, 50 °C; 515F-M/926R-M, 50 °C; 515F-Y/1391R, 60 °C; 515F-Y/1392R-M, 60 °C) for 10 seconds, and 68 °C for 30 seconds, followed by a final extension at 68 °C for 2 minutes. The PCR products were then purified, equalized, and pooled separately for each of the four primer pairs using AMPure XP beads (Beckman Coulter, Inc., Brea; sample: AmpureXP = 1 : 1.6). Primer dimers shorter than 200 bp were removed from each pooled library by two additional SPRI beads purification steps, in each of which the ratio of SPRIselect (Beckman Coulter) reagent to pooled library was set to 0.6 (v/v). This library was further purified with E-gel SizeSelect2 (Invitrogen, Carlsbad), and then primer-pair-specific DNA fragments (lengths including index sequences and sequencing adaptors: 515F-Y/926R, ca. 520-670 bp; 515F-M/926R-M, ca. 520-670 bp; 515F-Y/1391R, ca. 970-1120 bp; 515F-Y/1392R-M, ca. 970-1120 bp) were selectively obtained. The four libraries were respectively sequenced on a MiSeq i100 Plus system (Illumina, Inc., San Diego) with 2 × 301-bp paired-end setting for 515F-Y/926R and 515F-M/926R-M libraries and 2 × 501-bp paired-end setting for 515F-Y/1391R and 515F-Y/1392R-M libraries. Custom Rd1/Rd2 sequencing primers and index sequencing primers were used for the amplicon libraries, whereas standard PhiX sequencing primers were used for the PhiX control (Data S3).

### Bioinformatics pipeline for the sequencing data

Across the four Illumina sequencing runs, 112,369,342 read pairs passed the instrument filter, and 75,361,837 were assigned to samples or negative controls. Raw base-call files were demultiplexed and converted to FASTQ using BCL Convert v4.4.6 (Illumina): 1-bp mismatch was allowed for each of the forward and reverse indexes. The sequencing data were deposited in the DNA Data Bank of Japan (DDBJ) under BioProject accession no. PRJDB46271.

Read trimming, paired-end merging, and quality filtering were performed using VSEARCH v2.32.0 [63]. The final sequencing cycle was removed, leaving 300 or 500 bp per read (--fastq_trunclen_keep). In the paired-end workflow, we merged forward and reverse reads with a minimum overlap of 20 bp and allowed up to 10% mismatches within the overlap. Although most read pairs were expected to overlap by more than 20 bp, we used this short minimum overlap to reduce the loss of taxa with longer amplicons. For the 301- and 501-cycle libraries, the maximum mismatch counts were 30 and 50 and the accepted merged lengths were 250–600 and 500–1,200 bp, respectively. In addition to the paired-end workflow, we examined a forward-only single-end workflow to evaluate potential influence of merging failure on downstream data analyses. In the forward-only single-end workflow, we filtered demultiplexed forward reads independently and retained reads of the corresponding trimmed length. In both workflows, reads with more than two expected errors or any ambiguous bases were discarded (--fastq_maxee 2, --fastq_maxns 0).

For each primer-pair library and read-processing (paired-end or single-end) workflow, we dereplicated quality-filtered reads and inferred zero-radius operational taxonomic units (ZOTUs) using VSEARCH’s implementation of UNOISE3 (--cluster_unoise --minsize 4 --unoise_alpha 2.0) [63]. Putative chimeras were removed *de novo* using --uchime3_denovo. Reads were mapped to the retained ZOTU centroids at ≥97% identity (--usearch_global --id 0.97). Potential contaminants were removed using the prevalence method in decontam v1.30.0 [64] in R v4.5.2 (threshold = 0.5, normalize = FALSE), with counts summed across the three technical replicates of each sample. To exclude sequences other than small-subunit (SSU) rRNA genes, we screened ZOTU centroids with Barrnap v0.9 [65]. We clustered only non-contaminant ZOTUs with an SSU rRNA hit covering ≥80% of the centroid sequence. These ZOTUs were clustered at 97% sequence identity to generate OTUs (--cluster_size --id 0.97 --iddef 2), with counts summed across member ZOTUs within each replicate. ZOTU and OTU centroids were classified using VSEARCH SINTAX [63,66] with a confidence cutoff of 0.80 against the SILVA release 144 SSU Ref NR 99 genus-level reference (silva_nr99_v144_toGenus_trainset.fa.gz, reformatted for SINTAX).

For NITE DNA-Mock-002, expected 16S rRNA gene proportions were calculated from the reported per-genome copy numbers of the 15 strains, which were mixed at equal genome copy numbers. For the ZymoBIOMICS Microbial Community DNA Standard (D6305), we used the manufacturer’s theoretical 16S-only composition. For each technical replicate, quality-filtered merged reads were dereplicated and aligned directly to 16S rRNA reference sequences from NBRC-listed genomes or the Zymo Research v3 database using VSEARCH (--usearch_global, --iddef 2, --strand both, --top_hits_only). Assignments were evaluated at 97% sequence identity, with a minimum query coverage of 90%. Reads were assigned to the species with the highest identity. Ties across species were classified as ambiguous, and reads with no qualifying hit as unmatched. Proportions were calculated based on all quality-filtered merged reads, with their original counts and without rarefaction. For each mock community, the expected and observed compositions were visualized in two dimensions using principal coordinate analysis (PCoA) based on Bray–Curtis dissimilarities.

For the eight non-mock samples, we analyzed all retained SSU rRNA features and a prokaryotic subset assigned to *Bacteria* or *Archaea*, excluding chloroplasts and mitochondria from the subset. For each sample, dataset, and feature type (ZOTU or OTU), we rarefied all 24 profiles (four primer pairs × three technical replicates × two workflows) to their minimum read count using the rrarefy function in vegan v2.7-6 [67]. The inclusion of mitochondrial and chloroplast sequences was examined based on the all SSU rRNA data. We then compared taxonomic compositions at the genus, family, and order levels using the prokaryote sub-dataset. We also compared prokaryotic OTU richness and ZOTU-based taxonomic richness from genus to phylum across primer pairs and workflows. *Minisyncoccota* richness was calculated by subsetting the rarefied prokaryotic count tables.

### Phylogenetic reconstruction

To assess how amplicon length affected phylogenetic reconstruction, we compared V4–V5 (515F-Y/926R) and V4–V8 (515F-Y/1391R) sequences. In the comparative phylogenetic analysis, we excluded OTUs without a genus-level assignment from both libraries. We then explored pairs of corresponding OTUs between the two libraries. Specifically, we used VSEARCH to match V4–V5 OTUs to the 5′ end of V4–V8 OTUs, requiring at least 99% sequence identity and 100% coverage of the V4–V5 sequence. We retained an OTU pair only if both OTUs were assigned to the same order and family. When multiple V4–V5 OTUs within a family matched the same V4–V8 OTU, we retained only one of those pairs. Using the V4–V5 genus assignments, we selected families containing 3–10 genera, each represented by at least 3 matched OTU pairs. All retained pairs within the five selected families (*Flavobacteriaceae*, *Anaerolineaceae*, *Chitinophagaceae*, *Gemmataceae*, and *Gemmatimonadaceae*) were included as ingroup sequences. For each of the five target families, we selected one matched OTU pair from a different family as the outgroup, requiring concordant genus assignments across the two libraries. We searched within the same order first and expanded the search to the same class or, if necessary, the same phylum. For each family, sequences from the two libraries were aligned separately using the L-INS-i algorithm in MAFFT v7.490 [50]. We inferred neighbor-joining trees from the untrimmed alignments using Kimura two-parameter distances with pairwise deletion [68] in ape v5.8-1 [69]. We assessed internal branch support with 1,000 bootstrap replicates and rooted each tree at the midpoint of the branch separating the outgroup from the ingroup.

### Use of generative AI tools

OpenAI Codex based on GPT-5.6 Sol and GPT-6.2 Sol was used to assist with the development, revision, and debugging of Python (version 3.9.6) and R scripts used for the *in silico* and sequencing data analyses and those for figure generation from verifiable computational outputs. All AI-assisted code, analytical settings, and resulting outputs were reviewed, tested, and validated by the authors. The authors retain full responsibility for all analyses, results, and conclusions reported in this study.

## RESULTS

### Primer basic properties

In the Primer3-py analysis, the forward primer 799F and the reverse primers 785R, Pro805R, 806rB, 926R, and 926R-M showed melting temperatures below 55 °C (Fig. 2B). The relatively low melting temperatures of the 806- and 926R-family reverse primers resulted in substantial differences from those of the 515F-family forward primers (Fig. 2B). In contrast, such substantial forward–reverse melting-temperature mismatches were not observed when the 515F-family forward primers were paired with the 1192R-, 1193R-, 1391R-, and 1392R-family reverse primers (Fig. 2B). No strongly negative hairpin ΔG values were observed for the examined forward or reverse primers (ΔG > −5 kcal/mol for all primers; Fig. S2). Although several forward and reverse primers showed homodimer ΔG values below −10 kcal/mol (Fig. S3A–B), the potential adverse effects of homodimerization may be limited under PCR conditions with relatively high annealing temperatures (e.g., 60 °C). Heterodimer ΔG values were above −10 kcal/mol for all the forward–reverse primer pairs examined (Fig. S3C).

### *In silico* benchmark analysis

In the exploration of the SILVA sequence database, the primer pairs 515F-Y/806rB (ca. 300 bp) and 515F-Y/926R (ca. 400 bp), both of which have been reported in previous studies to provide high taxonomic coverage [25], exhibited very high coverage across both *Bacteria* and *Archaea* (Fig. 3; Figs. S4–5). Specifically, at the ≤1-bp mismatch setting, the 515F-Y/806rB pair covered 92.4% of bacterial and 94.0% of archaeal sequences among 365,137 eligible SILVA sequences, whereas the 515F-Y/926R pair covered 93.4% of bacterial and 94.9% of archaeal sequences. In contrast, when the reverse primer 926R was paired with modified versions of the 27F- and 341F-family primers located upstream of the V1 and V3 regions (i.e., 27Fmod and Pro341F), archaeal coverage was substantially reduced to 0.01% and 83.6%, respectively (Fig. 3). Therefore, we set the upstream position of the V4 region (i.e., the 515F-family position) for the forward primer in the subsequent exploration of primer pairs capable of amplifying longer 16S rRNA regions with broad taxonomic coverage. Although relatively conserved nucleotide sites were present downstream of the V7 region, the 1192R- and 1193R-family primers exhibited less than 30% coverage for *Archaea* when paired with the 515F-family primers (Fig. 3).

**Fig. 3.**
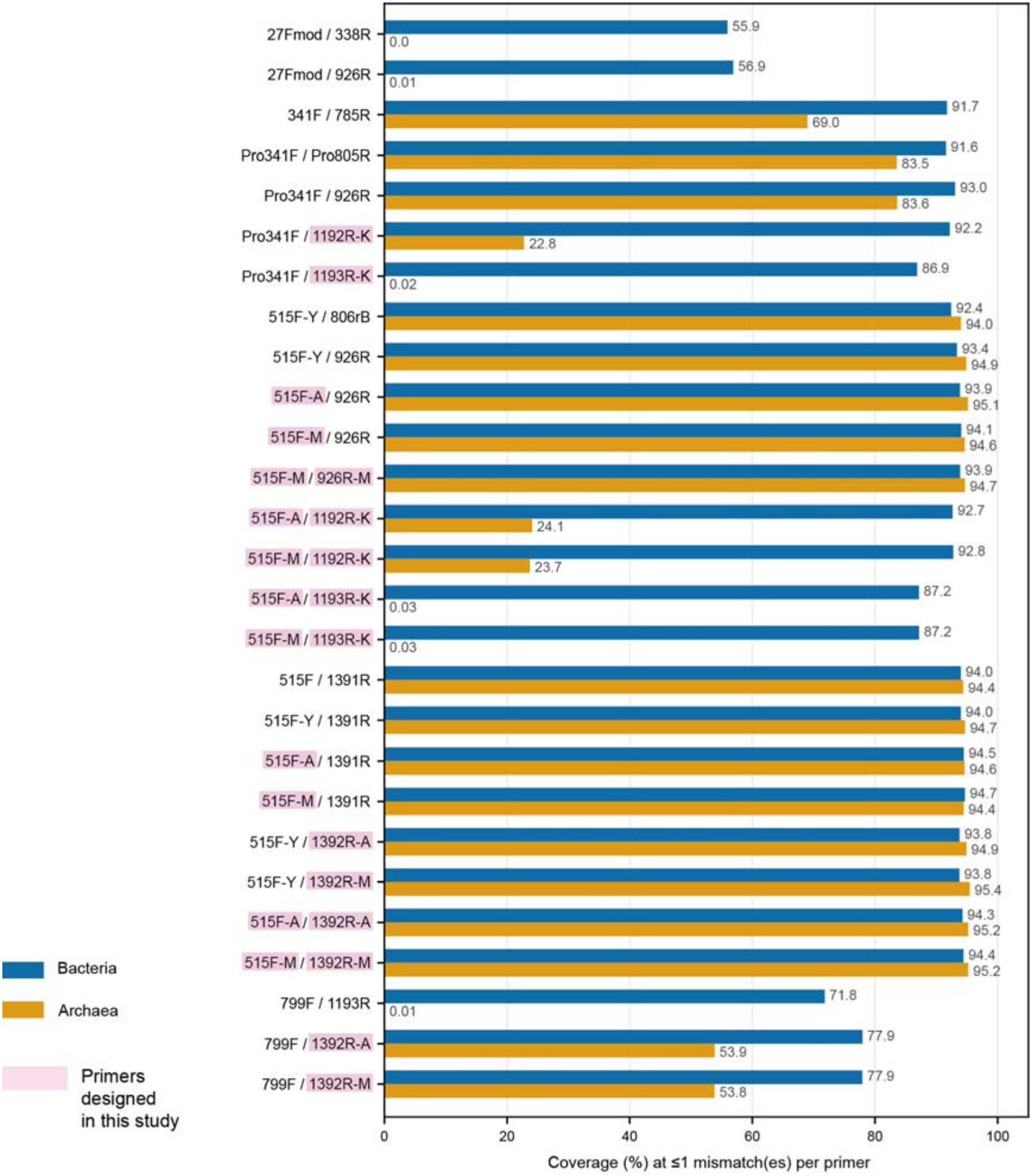
Overall taxonomic coverage across Bacteria and Archaea. The taxonomic coverage of each primer pair was assessed by an *in silico* analysis of 353,999 bacterial and 11,138 archaeal sequences with ungapped lengths of ≥1,425 nt in the SILVA database. A reference sequence was considered covered when both primer-binding sites were present in the expected orientation, each primer contained no more than one mismatch, and the three 3′-terminal positions were perfectly matched. Results at the ≤1-mismatch-per-primer threshold are shown. Primers designed in this study are highlighted.

By focusing on a position downstream of the V8 region, we found that the published primer pair 515F-Y/1391R, which targeted ca. 900-bp sequences spanning the V4–V8 region (Fig. 1B; Figs. S6–9), covered 94.0% of bacterial and 94.7% of archaeal sequences at the ≤1-bp mismatch setting (Fig. 3). However, a phylum-level coverage analysis indicated that this primer pair showed less than 60% coverage for the bacterial phylum *Minisyncoccota* and the archaeal phyla *Candidatus* Micrarchaeota and *Candidatus* Nanohalarchaeota (Fig. 4; Figs. S10–12). In contrast, the newly designed primer pair 515F-A/1392R-A showed greater than 70% coverage for all bacterial and archaeal phyla examined (Fig. 4), while covering 94.3% of bacterial and 95.2% of archaeal sequences overall (Fig. 3). Another newly designed primer pair, 515F-M/1392R-M, showed even higher coverage for *Minisyncoccota* (89.1%; Fig. S13), whereas its coverage for the archaeal phylum *Ca.* Micrarchaeota was the same as that of 515F-Y/1391R (Fig. 4). The primer pair 515F-M/1392R-M covered 94.4% of bacterial and 95.2% of archaeal sequences (Fig. 3).

**Fig. 4.**
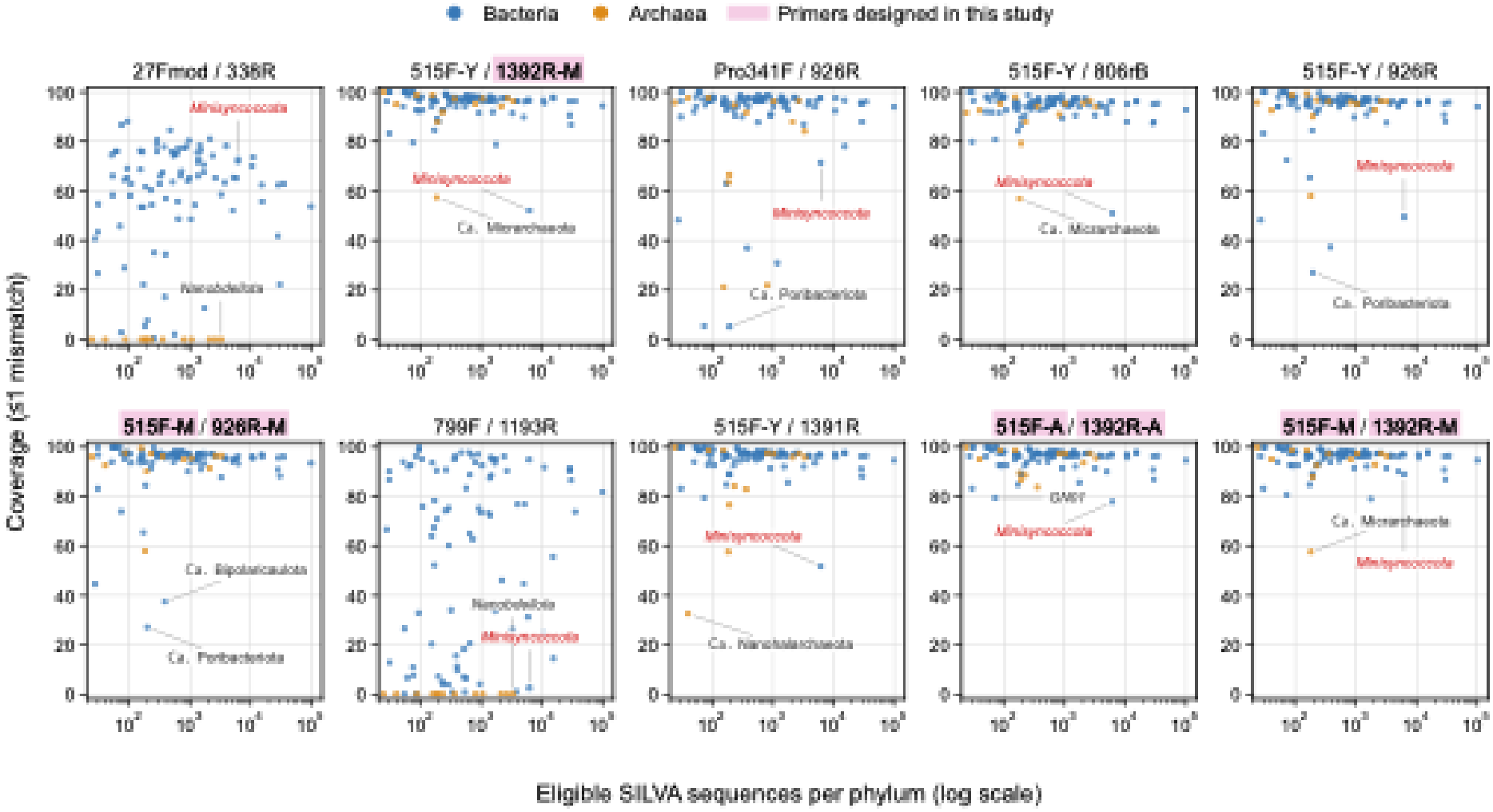
Phylum-level taxonomic coverage. For each bacterial and archaeal phylum, the coverage of each primer pair was assessed based on an *in silico* analysis of the SILVA database. The number of eligible SILVA reference sequences per phylum and coverage at the ≤1-mismatch-per-primer threshold are shown on the horizontal and vertical axes, respectively. Primers designed in this study are highlighted.

With respect to the amplification of *Minisyncoccota* sequences, the published primer pairs 515F-Y/806rB and 515F-Y/926R showed coverage of 51.1% and 49.4%, respectively, at the ≤1-bp mismatch setting (Figs. 4 and S13). In contrast, the primer pair 515F-M/926R-M, which was newly designed for potential use with 2 × 300-bp paired-end sequencing, covered 93.2% of *Minisyncoccota* sequences (Figs. 4 and S13).

A detailed analysis of amplicon length showed that amplification of *Minisyncoccota* sequences with the V4–V8 primer pairs can yield primer-free amplicons exceeding 1,000 bp, which cannot be fully recovered by 2 × 500-bp paired-end sequencing because of insufficient overlap between forward and reverse reads (Fig. S14). To investigate the cause of this substantial length variation, we then examined the potential contribution of intron insertions within 16S rRNA gene sequences. Infernal analysis using Rfam models suggested that group-I introns were present in 3 of the 6,205 *Minisyncoccota* SILVA sequences examined, whereas no group-II introns were detected (Fig. S15). The archaeal phyla *Ca.* Micrarchaeota and *Ca.* Nanohalarchaeota, which belong to *Nanobdellati*, also showed relatively large variation in amplicon length (Fig. S14). However, neither group-I nor group-II introns were detected in their 16S rRNA gene sequences (Fig. S15).

The off-target coverage analysis indicated that both published and newly designed primer pairs targeting the V4–V5 region (i.e., combinations of 515F-family forward primers with 926R-family reverse primers) showed ca. 60% and 64% off-target coverage for mitochondrial and chloroplast sequences, respectively, at the ≤1-mismatch-per-primer threshold (Fig. S16). The V4 primer pair 515F-Y/806rB showed lower off-target coverage, with values of 26.2% for mitochondrial and 37.7% for chloroplast sequences. Primer pairs targeting the V4–V8 region (i.e., combinations of 515F-family forward primers with 1391R- or 1392R-family reverse primers) showed intermediate off-target coverage relative to the V4 and V4–V5 primer pairs, with values of 45–52% for mitochondrial and 55–59% for chloroplast sequences (Fig. S16). The combinations of the forward primer 799F with 1392R-A or 1392R-M, which amplify the V5–V8 region, substantially reduced off-target coverage for both mitochondrial (17–19%) and chloroplast (<1%) sequences (Fig. S16). However, this enhanced selectivity was accompanied by substantially reduced taxonomic coverage across *Bacteria* (77.9% for both primer pairs) and *Archaea* (53.9% and 53.8% for 799F/1392R-A and 799F/1392R-M, respectively). Primer pairs combining Pro341F or a 515F-family forward primer with 1192R-K or 1193R-K also showed relatively low off-target coverage (<22% for mitochondrial and <30% for chloroplast sequences; Fig. S16), but showed very low archaeal coverage (Fig. 3).

### Experimental evaluation across diverse sample types

For the NITE mock community, 515F-Y/926R yielded the composition closest to the expected composition, as measured by Bray–Curtis dissimilarity (Fig. 5). For the Zymo mock community, both V4–V5 primer pairs yielded compositions closer to the expected composition than either V4–V8 pair (Fig. 5B). Across both mock communities, unmatched reads accounted for 7.6–12.4% of reads in the V4–V8 libraries and 2.1–3.4% in the V4–V5 libraries (Fig. 5A). In the NITE mock community, reads assigned to *Cutibacterium acnes* were underrepresented across all four primer pairs. Mean proportions were 0.11–0.17% for the V4–V5 pairs and 0.25–0.30% for the V4–V8 pairs, compared with an expected proportion of 3.16% (Fig. 5A).

**Fig. 5.**
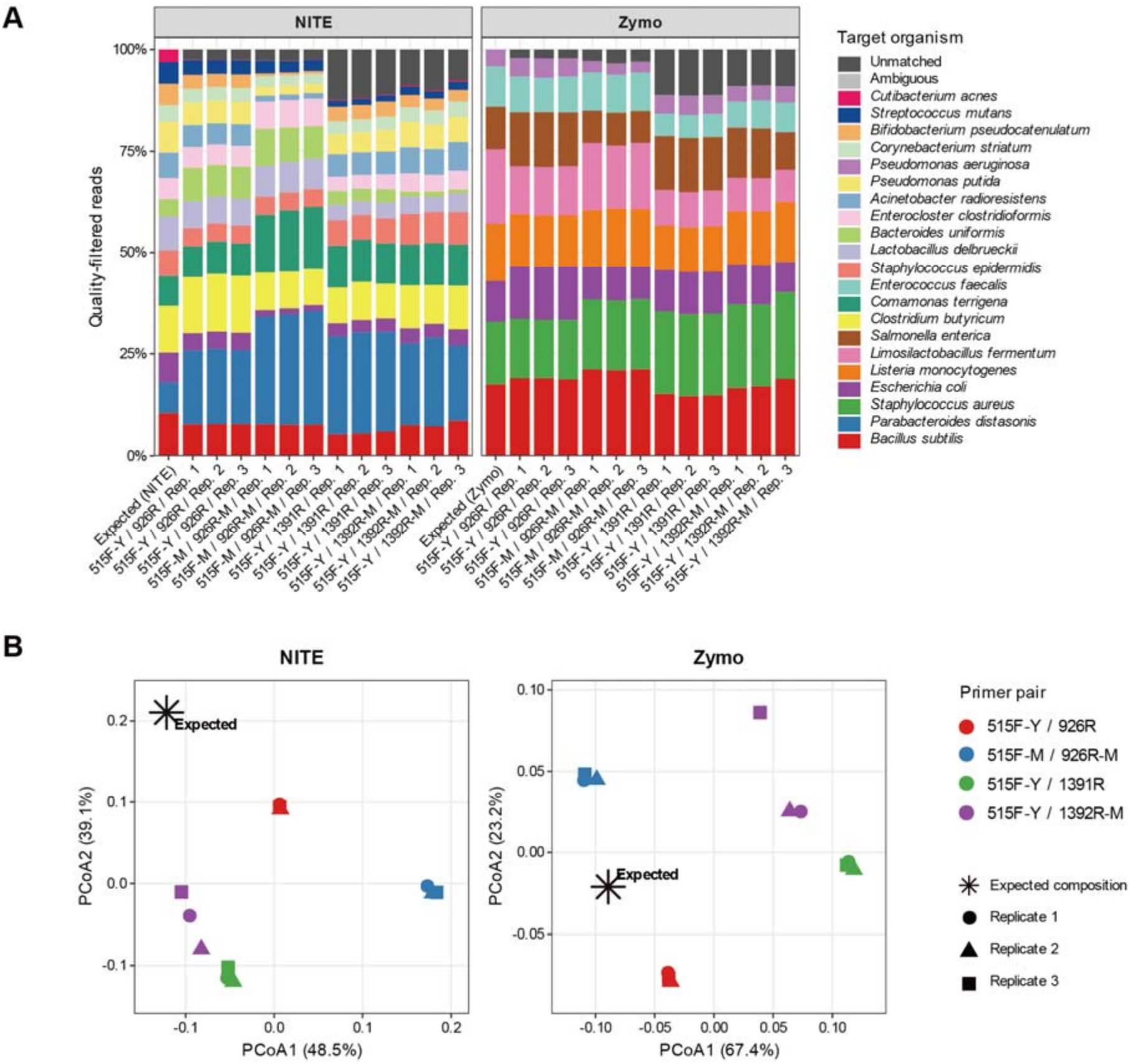
Mock community sequencing analysis. **A** Compositions of sequencing reads. For each of the four primer pairs examined in the experimental assay (515F-Y/926R, 515F-M/926R-M, 515F-Y/1391R, and 515F-Y/1392R-M), estimated prokaryotic community compositions were aligned with expected community compositions of the NITE DNA-Mock-002 and the ZymoBIOMICS Microbial Community DNA Standard (D6305). For each of the three technical replicates, quality-filtered paired-end reads were dereplicated and aligned directly to 16S rRNA reference sequences from NBRC-listed genomes or the Zymo Research v3 database using VSEARCH. **B** Principal coordinate analysis. The community compositions of technical replicate samples are mapped on the two-dimensional surface of principal coordinate analysis (PCoA) with expected compositions.

Chloroplast reads accounted for substantial fractions of the plant leaf, plant root, and seawater profiles across all four primer pairs (Fig. 6A). Across primer pairs and workflows, mean chloroplast read proportions ranged from 91.6% to 99.7% in the leaf sample and from 30.6% to 46.6% in the root sample. Mitochondrial reads accounted for smaller fractions in these samples. The common rarefaction depth for the leaf sample was 278 prokaryotic reads per technical replicate, limiting comparisons of its prokaryotic composition.

**Fig. 6.**
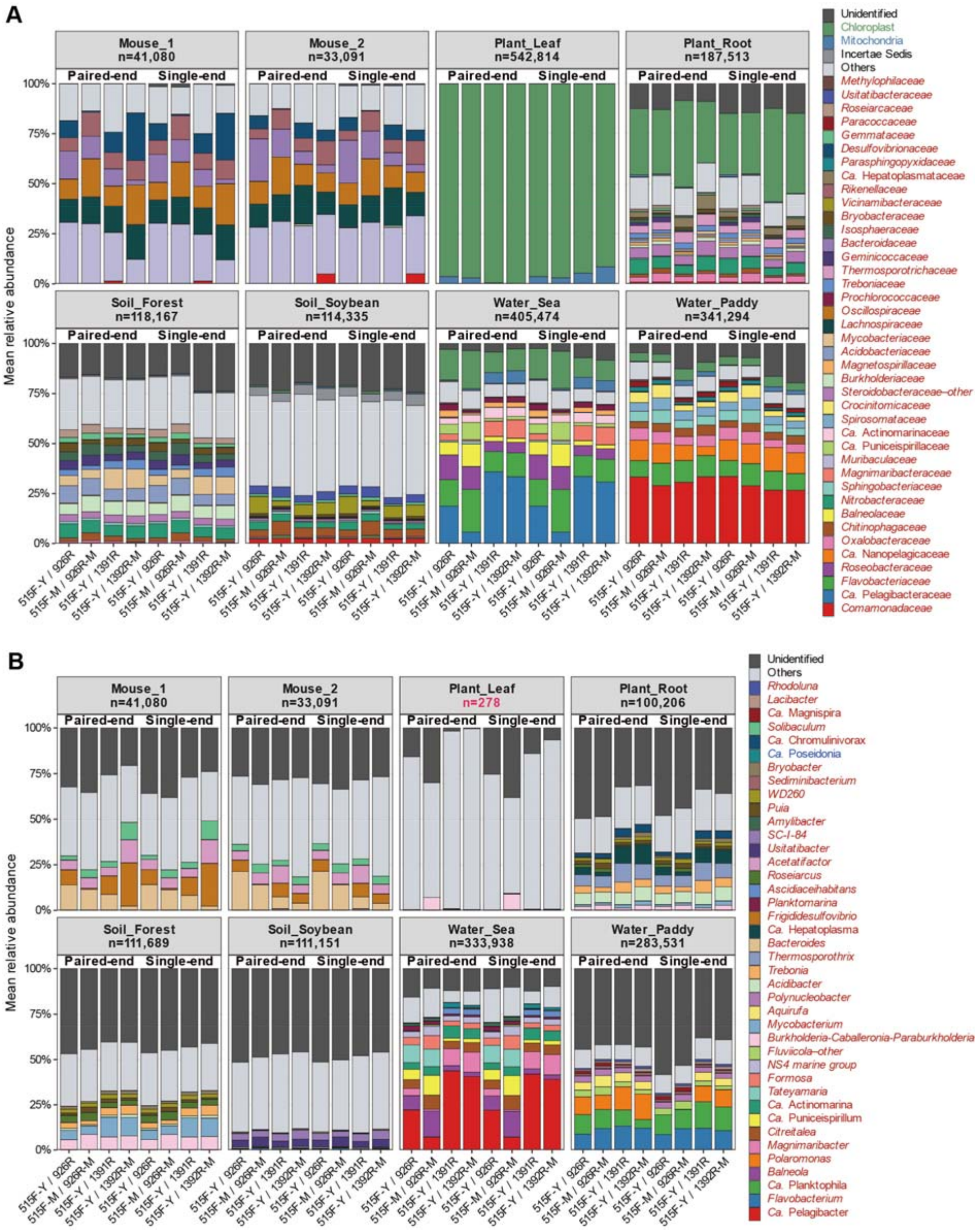
Taxonomic compositional analyses of diverse ecosystem samples. **A** All rarefied reads. For each of the four primer pairs examined in the experimental assay (515F-Y/926R, 515F-M/926R-M, 515F-Y/1391R, and 515F-Y/1392R-M), the family-level compositions of paired-end and forward-only single-end reads are shown for each of the animal-associated, plant-associated, soil, and aquatic microbiome samples. For each of the eight samples, the sequencing reads were rarefied to the minimum read count across 24 profiles (four primer pairs × three technical replicates × two workflows) to its minimum read count indicated in each panel. Mean compositions across three technical replicates are shown. Not only prokaryotic OTUs but also non-prokaryotic OTUs (e.g., mitochondrial and chloroplast sequences) are included in this compositional analysis. **B** Prokaryotic data. The genus-level community compositions are shown after removing non-prokaryotic OTUs. Due to the high proportions of chloroplast and mitochondrial reads, the number of prokaryotic reads retained after rarefaction was only 278 for the plant leaf sample. The names of bacterial and archaeal taxa are shown in red and blue, respectively. See Figure S17 for results at the family and order levels.

Within each primer pair, prokaryotic profiles were generally similar between the paired-end and forward-only single-end workflows. However, a limitation of V4–V5 single-end profiling was evident in the paddy water sample (Fig. 6B). *Polaromonas* accounted for 8.0–9.7% of prokaryotic reads in the paired-end profiles from the two V4–V5 primer pairs, but no reads were assigned to this genus in either 300-bp forward-only profile. The short forward reads may have provided insufficient sequence information for genus-level assignment. By contrast, *Polaromonas* was detected in both workflows for both V4–V8 primer pairs. The proportion of reads unassigned at the genus level was generally lower for the V4–V8 pairs in both workflows (Fig. 6B). The two V4–V8 primer pairs yielded broadly similar profiles for most samples, with some genus- and family-level differences in the mouse gut samples (Fig. 6B and Fig. S17).

Prokaryotic taxonomic richness was generally higher with the V4–V5 primer pairs across the ranks examined (Fig. 7A and Figs. S18–19). Among the V4–V8 pairs, 515F-Y/1391R yielded higher mean family richness than 515F-Y/1392R-M in both workflows for five of the seven samples compared. Seawater and paddy water were the exceptions to this cross-workflow pattern (Fig. 7A). The plant leaf sample was excluded from this comparison because of its low prokaryotic rarefaction depth.

**Fig. 7.**
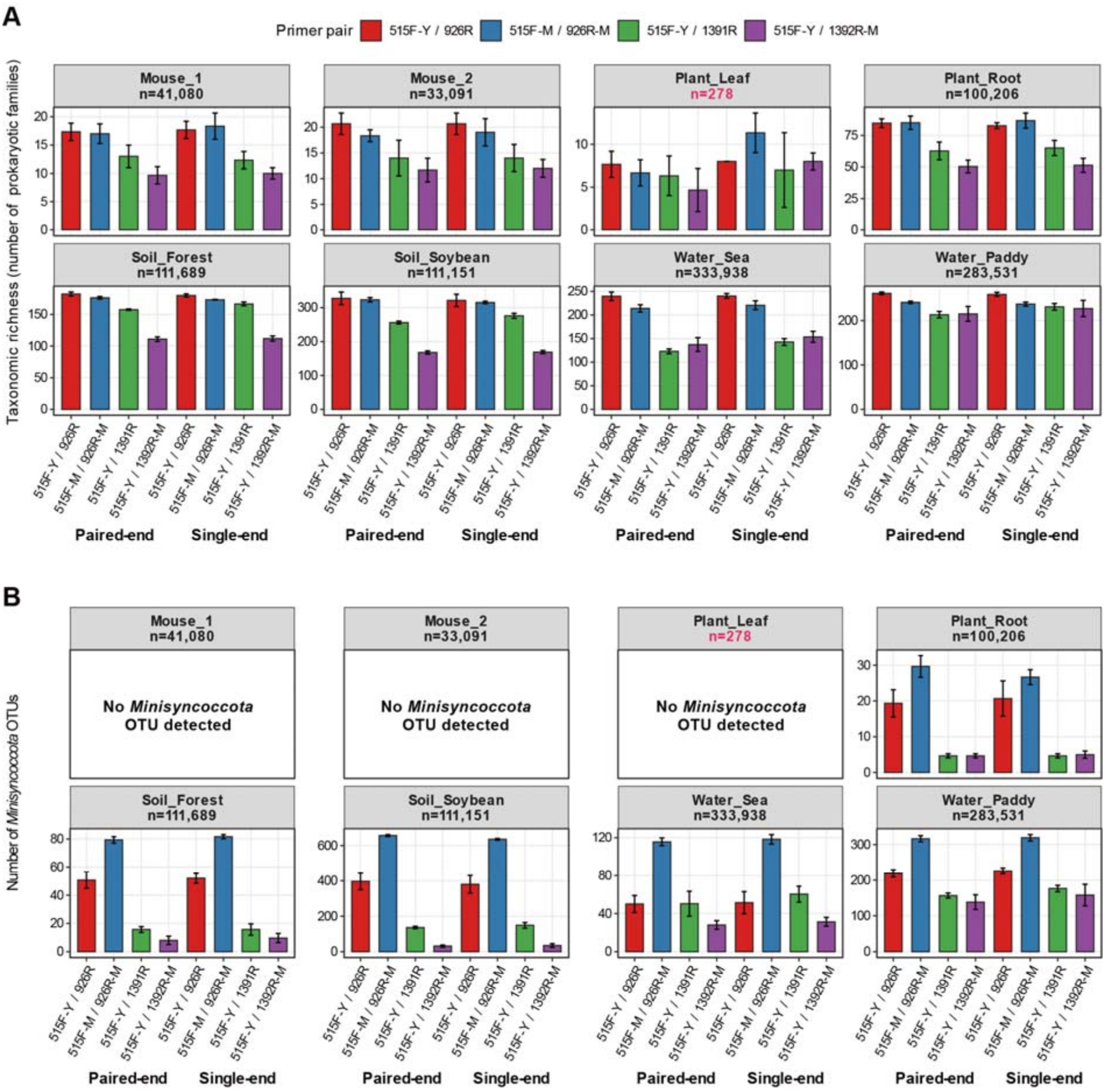
Taxonomic richness. **A** Number of detected families. For each of the four primer pairs examined in the experimental assay (515F-Y/926R, 515F-M/926R-M, 515F-Y/1391R, and 515F-Y/1392R-M), the number of detected prokaryotic families are shown respectively for the paired-end and forward-only single-end datasets. For each of the eight samples, the sequencing reads were rarefied to the minimum read count across 24 profiles (four primer pairs × three technical replicates × two workflows) to its minimum read count indicated in each panel. Due to the high proportions of chloroplast and mitochondrial reads, the number of prokaryotic reads retained after rarefaction was only 278 for the plant leaf sample. Mean taxonomic richness across three technical replicates is shown with error bar representing standard deviation. **B** *Minisyncoccota* OTU richness. The number of detected *Minisyncoccota* OTUs is shown. No *Minisyncoccota* OTU was detected for the mouse fecal and plant-leaf samples.

The 515F-M/926R-M pair yielded the highest mean *Minisyncoccota* OTU richness in both workflows for all five samples in which the phylum was detected after rarefaction. No *Minisyncoccota* reads were detected after rarefaction in either mouse gut sample or in the plant leaf sample (Fig. 7B). Differences among primer pairs were less pronounced at the genus and family levels (Fig. S20). In the SILVA 144 reference, 90.2% of *Minisyncoccota* sequences were listed as *Incertae Sedis* at the genus level and 87.5% at the family level (Fig. S21).

### Phylogenetic reconstruction

In the neighbor-joining analysis of *Flavobacteriaceae*, *Flavobacterium*, *Citreitalea*, and the NS4 marine group were each recovered as monophyletic in both trees (Fig. 8). *Flavobacterium* received 100% bootstrap support in both trees. By contrast, bootstrap support for *Citreitalea* was only 49% in the V4–V5 tree (515F-Y/926R), whereas it reached 99% in the V4–V8 tree (515F-Y/1391R). A similar increase in bootstrap support was observed for the NS4 marine group (from 66% in the V4–V5 tree to 100% in the V4–V8 tree). Higher bootstrap support in the V4–V8 than in the V4–V5 analyses was also observed for the remaining four families (*Anaerolineaceae*, *Chitinophagaceae*, *Gemmataceae*, and *Gemmatimonadaceae*), although monophyly was not recovered for some genera even in the V4–V8 dataset, potentially owing to an insufficient number of informative nucleotide substitutions, taxonomic misassignments, or actual paraphyly of these taxa (Figs. S22–25).

**Fig. 8.**
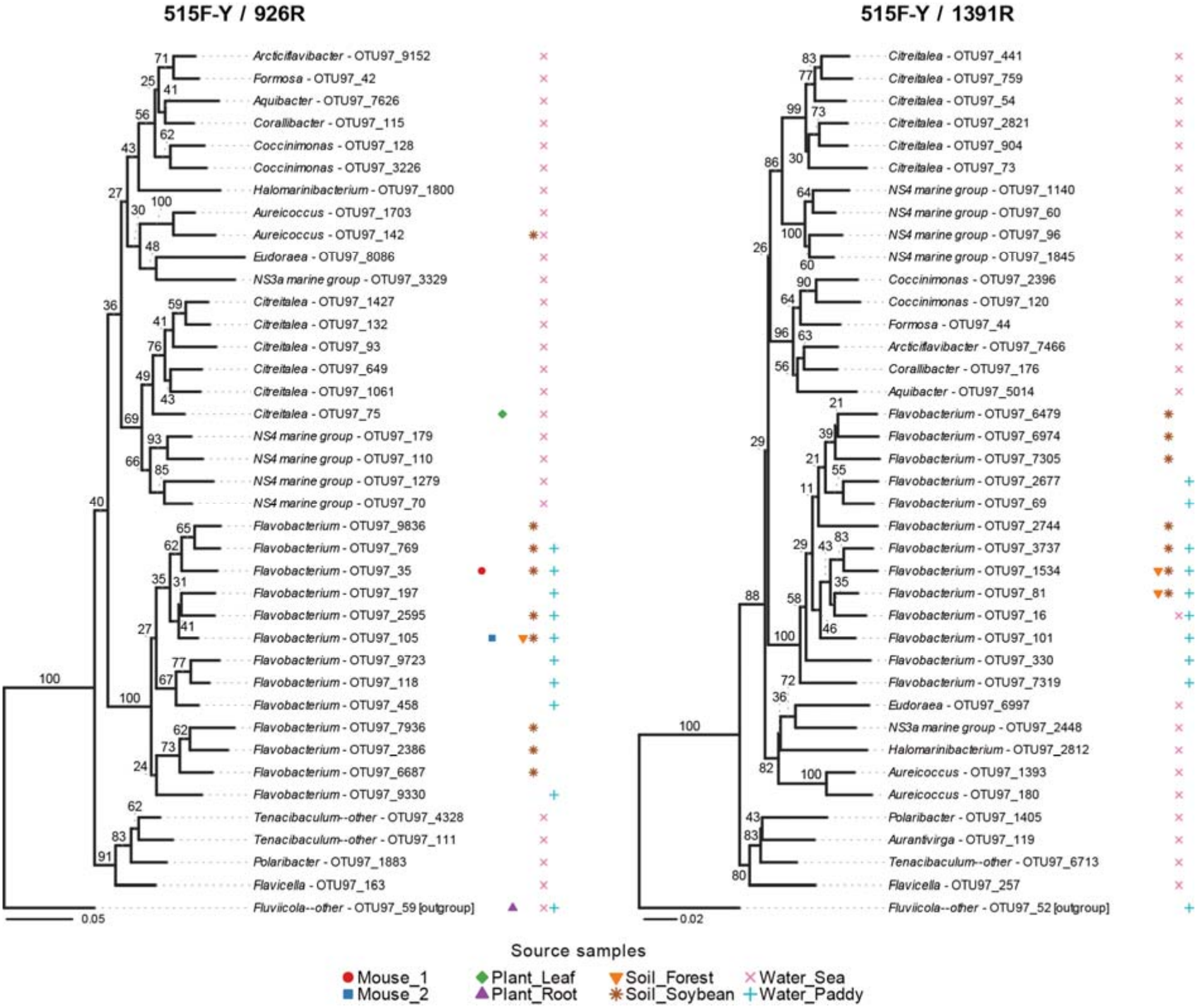
Phylogenetic resolution. To evaluate the extent to which amplicon length could affect phylogenetic inferences, V4–V5 (515F-Y/926R) and V4–V8 (515F-Y/1391R) sequencing datasets were compared by using *Flavobacteriaceae* as an example. After exploring corresponding OTUs between the V4–V5 and V4–V8 data, neighbor-joining trees were reconstructed respectively for the two datasets. Each tree included one *Fluviicola*-affiliated OTU from *Crocinitomicaceae* as the outgroup. Branch support was evaluated based on 1,000 bootstrap replicates.

## DISCUSSION

In this study, we conducted a systematic evaluation of 16S rRNA amplicon sequencing approaches, focusing on taxonomic coverage and the potential use of ca. 900-bp amplicons. The *in silico* analysis based on the SILVA database indicated that the newly designed primers provided improved coverage of poorly characterized microbial-dark-matter taxa. Subsequent sequencing analyses using the Illumina MiSeq i100 platform showed how taxonomic coverage vary depending on applied primer pairs. The analysis also indicated improved phylogenetic inference with the V4–V8 region sequencing, whereas the proportion of identified sequences were comparable between the V4–V5 and V4–V8 region analyses at the genus level, the finest taxonomic level reliably evaluated with the SILVA database. In addition, the sequencing analysis provided practical insights into the selection of PCR primers for respective microbiome research objectives. Specifically, the experimental evaluation revealed trade-offs associated with extended amplicon lengths and increased primer degeneracy, including differences between predicted taxonomic coverage and observed microbial diversity.

The *in silico* exploration of the SILVA database showed that the newly designed primers retained the broad taxonomic coverage of previously published primer pairs targeting the V4 or V4–V5 region. In contrast to other forward primers targeting positions upstream of the 515F-family binding site, the 515F-family primers showed high coverage across both *Bacteria* and *Archaea* (Fig. 3), reflecting the presence of highly conserved nucleotide sites at their target position. Combining the 515F-family forward primers with the 1391R and 1392R-family reverse primers provided high coverage across both prokaryotic domains (>93% at the ≤1-bp mismatch setting for both *Bacteria* and *Archaea*; Fig. 3). The resulting ca. 900-bp amplicons encompass nearly all variable regions from V4 onward, except for the short V9 region (ca. 30 bp; Figs. 1–2). Given the limited availability of sufficiently conserved nucleotide sites suitable for universal prokaryotic primer design in regions upstream of the 515F-family binding site [25,26], targeting the ca. 900-bp V4–V8 region is expected to capture nearly the maximum sequence information practically available with 2 × 500-bp paired-end 16S rRNA sequencing. Although nearly the entire 1.5-kb 16S rRNA gene can be analyzed using Element AVITI LoopSeq, PacBio Kinnex, and Oxford Nanopore sequencing technologies [42,70–72], commonly used primer pairs targeting the full-length 16S rRNA gene may show limited coverage of certain bacterial and archaeal lineages. Thus, whereas full-length V1–V9 amplicon sequencing is expected to provide greater species- or strain-level resolution [41,45], V4–V8 sequencing offers an alternative for profiling diverse microbiomes containing both bacteria and archaea, with the advantage of compatibility with short-read sequencing platforms. The V4–V8 primer pairs examined in this study may also be adapted for PacBio and Oxford Nanopore sequencing, extending the potential benefits of their improved *in silico* taxonomic coverage beyond Illumina-based analyses.

The phylum-level *in silico* analysis indicated that the newly designed forward primers could improve the detection of *Minisyncoccota*, whose sequences are often poorly amplified by commonly used primer pairs [37,73,74] (Fig. 4). The bacterial phylum *Minisyncoccota*, previously referred to as the Candidate Phyla Radiation (CPR), has been detected across diverse environments, including soils, freshwater systems, groundwater, and marine sediments, and is also present in human and other animal gut microbiomes [36,37,73]. This microbial-dark-matter phylum is largely unculturable and is characterized by small cell sizes (200–300 nm), small genomes (ca. 1 Mbp), and limited metabolic capabilities [39,75]. Consistent with these basic properties, some ecologically characterized *Minisyncoccota* lineages exhibit ectoparasitic or ectosymbiotic lifestyles in which they attach to bacterial hosts and obtain metabolic resources from them [40], potentially influencing host population dynamics and broader microbial community dynamics [76]. By improving the detection of *Minisyncoccota*, the newly designed primers are expected to enhance our understanding of how their potential top-down effects on host populations may propagate through microbial interaction networks and influence microbiome dynamics.

In addition to developing primers with improved *in silico* coverage of *Minisyncoccota*, we also designed primers to improve coverage of poorly characterized archaeal phyla such as *Ca.* Micrarchaeota and *Ca.* Nanohalarchaeota (Fig. 4). These phyla belong to the superphylum *Nanobdellati* (formerly referred to as the “DPANN” superphylum), many members of which are characterized by small cell sizes (200–400 nm), small genomes (ca. 1 Mbp), and host-dependent ectosymbiotic lifestyles [39,77]. Thus, these archaeal lineages share several biological characteristics with *Minisyncoccota* lineages [39]. Presumably due to their host-dependent lifestyles and the resultant rapid evolutionary divergence [78], *Ca.* Micrarchaeota and *Ca.* Nanohalarchaeota exhibit substantial sequence divergence [79,80], making the design of broadly applicable DNA metabarcoding primers challenging. By optimizing degenerate nucleotide positions in primer sequences, we improved the predicted coverage of *Ca.* Micrarchaeota and *Ca.* Nanohalarchaeota. The newly designed primers, 515F-A and 1392R-A, are expected to facilitate investigations into the prevalence and potential ecological roles of *Nanobdellati* archaea in diverse environments, including extreme habitats such as acid mine drainage and hypersaline systems in which members of the superphylum are frequently detected [81–83].

These prospects for exploring microbial-dark-matter diversity were partially supported by the MiSeq i100 sequencing results. The experimental assay indicated that the primer pair 515F-M/926R-M yielded more *Minisyncoccota* OTUs than the corresponding published primer pair targeting the V4–V5 region (515F-Y/926R) (Fig. 7B). Nonetheless, both *Minisyncoccota* OTU richness and overall prokaryotic family-level richness were lower with the V4–V8 primer pairs than with the V4–V5 primer pairs (Fig. 7A–B). This result highlights potential limitations of V4–V8 amplicon sequencing. For example, the V4–V8 rRNA gene region may exhibit greater length variation than the V4–V5 region and hence V4–V8 analyses may contain greater PCR amplification biases favoring taxa with shorter amplicons. In addition, greater length variation may introduce further biases during Illumina library preparation and sequencing, potentially favoring shorter DNA fragments. Overall, whereas the advantage of the newly designed primers for detecting *Minisyncoccota* was evident in the V4–V5 analysis, the performance of V4–V8 primer pairs requires more careful evaluation.

The experimental comparison of published and newly designed primers also revealed potential complexities in PCR amplification. Although the addition of degenerate bases increased the number of detected *Minisyncoccota* OTUs in the V4–V5 analysis (Fig. 7B), the low-degeneracy published primer pair (515F-Y/926R; forward and reverse primer degeneracies of 4 and 16, respectively) reproduced the expected mock community compositions more accurately than the high-degeneracy redesigned primer pair (515F-M/926R-M; 32 and 24, respectively) (Fig. 5). In addition, in the V4–V8 analysis, the newly designed reverse primer 1392R-M (degeneracy = 24) yielded much lower *Minisyncoccota* diversity in some samples (Fig. 7B). These complicated experimental results unexpected from *in silico* analyses warrant further investigation, particularly regarding their dependence on PCR conditions. For example, proofreading DNA polymerases, which are commonly used in DNA metabarcoding to reduce PCR-induced sequence errors, may have unexpected effects on primer specificity. Specifically, in addition to removing misincorporated nucleotides during DNA synthesis, these polymerases can edit annealed primer sequences through their 3′-to-5′ exonuclease activity [60,61]. Primer–template mismatches can therefore be removed, potentially reducing differences in amplification efficiency among primers with different levels of degeneracy. Indeed, our supplementary analyses of mock community sequencing data revealed off-target amplification despite the presence of multiple primer–template mismatches (Fig. S26). Although phosphorothioate modifications can inhibit such primer editing and thereby reduce off-target amplification [60,61], they may also reduce amplification of target taxa whose primer-binding sites contain mismatches. Therefore, the published primer pair 515F-Y/1391R may be a reliable choice for V4–V8 amplicon sequencing using proofreading DNA polymerases. Nonetheless, when DNA polymerases lacking proofreading activity (e.g., Taq DNA polymerase) are used, as is often the case in assays involving crude samples, high-degeneracy primers may provide greater taxonomic coverage and richness than low-degeneracy primers, even in V4–V8 sequencing.

Although short-read amplicon sequencing has been widely used to survey prokaryotic diversity, advances in long-read whole-genome sequencing technologies have expanded opportunities for microbiome research [84–86]. With continued improvements in bioinformatic tools, shotgun metagenomic sequencing using PacBio and Oxford Nanopore platforms enables the reconstruction of high-quality prokaryotic genomes from complex microbial communities [87,88]. Such metagenome-assembled genomes (MAGs) provide information on microbiome-scale functional potential [84,89,90] and metabolic interactions among microbial species (e.g., cross-feeding) [91,92] that cannot be directly inferred from amplicon sequencing alone. However, shotgun metagenomic sequencing is generally more costly than amplicon sequencing and requires substantial computational resources [93,94]. One potential approach to balancing these costs and benefits is to use amplicon sequencing to characterize community compositions across individual samples and combine these data with reference MAG databases generated by shotgun sequencing of pooled microbiome samples. Specifically, 16S rRNA amplicon sequences from individual samples can be mapped on 16S rRNA gene sequences in MAG databases to infer the gene repertoires of the corresponding microbial populations. This approach has recently been explored using full-length 16S rRNA gene sequences obtained with the PacBio Kinnex platform [72], and its computational framework may also be applicable to V4–V8 amplicons, irrespective of sequencing platforms (Illumina, PacBio, or Oxford Nanopore). Importantly, MAGs from short-read assemblies often lack complete 16S rRNA gene sequences because of difficulties in assembling conserved and repetitive rRNA operons [84,86]. Consequently, integrating low-cost amplicon sequencing of individual microbiome samples with shotgun long-read sequencing of a limited number of pooled samples may provide a practical framework for profiling microbiome-scale functional potential across hundreds of samples.

Despite the utility of high-coverage and high-resolution profiling of prokaryotic diversity, its application requires awareness of potential pitfalls and limitations. First, PCR conditions should be optimized according to the taxonomic coverage, off-target amplification potential, and melting-temperature characteristics of each primer pair. Annealing temperature, for example, should be optimized for each primer pair and PCR buffer–enzyme combination to achieve broad taxonomic coverage while minimizing amplification of non-target sequences, such as mitochondrial or chloroplast sequences of eukaryotic hosts or non-target regions within prokaryotic genomes [95,96]. Second, because even small amounts of adapter dimers can interfere with cluster generation and substantially reduce the yield of usable sequencing reads on the MiSeq i100 and other Illumina platforms using patterned flow cells, sequencing libraries should be prepared carefully. Unique dual indexes are also recommended to minimize sample misassignment due to index hopping [97,98]. For practical implementation, the complete fusion-primer sequences used in this study, including the index sequences, are provided in Data S3. Third, recent Illumina sequencing platforms may require adjustments to bioinformatic pipelines because of changes in sequencing quality-score representation. Specifically, quality scores from the MiSeq i100 and other recent Illumina sequencers are reported in four bins (Q2, Q9, Q23, and Q38), which may affect error modeling in the DADA2 pipeline [99]. To avoid potential artifacts associated with this issue, we used a VSEARCH-based pipeline [63] in this study. Although DADA2 provides an error-estimation script for binned quality scores, its performance needs systematic benchmark analyses. Fourth, whereas longer sequence information is generally expected to allow finer-level taxonomic identification, the potential for strain-level identification requires detailed evaluation focusing on specific lineages of microbes. Fifth, whereas targeting the V4–V8 region provides additional nucleotide variation for phylogenetic reconstruction, further improvements may be achieved by extending the target region to include V9. Although we did not consider this potential extension because of the increased risk of paired-end merging failure, inclusion of the ca. 30-bp V9 region warrants further investigation if the read length of short-read sequencing technologies is further extended.

## CONCLUSIONS

Through complementary *in silico* and experimental evaluations, we systematically assessed approaches to prokaryotic diversity profiling, with particular emphasis on improving primer coverage of poorly characterized microbial taxa and evaluating ca. 900-bp amplicon sequencing for improved taxonomic assignment and phylogenetic inferences. Our results highlighted potential trade-offs between taxonomic coverage and resolutions in taxonomic assignment and phylogenetic reconstruction, providing practical guidance for selecting primer pairs according to research objectives. Strategic integration of this ca. 900-bp amplicon sequencing approach with long-read MAG analyses may enable high-throughput profiling of microbial functional potential across hundreds of microbiome samples. Moreover, combining the V4–V8 DNA metabarcoding approach with quantitative amplicon sequencing of time-series samples [100–102] is expected to provide new insights into microbiome dynamics and functioning. Continued advances in microbiome sequencing technologies will be essential for understanding the principles governing microbiome assembly and for harnessing microbial functions across diverse ecosystems.

## Acknowledgments

ChatGPT (OpenAI) was used to assist with the development of analysis code and English-language editing. All AI-assisted outputs were reviewed and verified by the authors.

## Authors’ contributions

HT designed the research with IH and HF. MF, AM, KI, MN, TKa, TKo, and TKt prepared samples for the experimental analysis. HT conducted the primer design and taxonomic coverage analysis. IH, HF, MN, and HT designed the molecular experiments. IH, HF, HA, CW, and AM performed the molecular experiments. HT and HF analyzed the sequencing data. HT wrote the manuscript with IH, HF, HA, AM, MN, TKa, TKo, and TKt.

## Availability of data and material

The DNA sequence data have been deposited to the DNA Data Bank of Japan [DDBJ Bioproject, PRJDB46271; available also from the NCBI site (https://www.ncbi.nlm.nih.gov/)]. The computer codes for the taxonomic coverage analysis (https://zenodo.org/records/24914040), unique dual index design (https://doi.org/10.5281/zenodo.24912799), and the bioinformatic analysis of sequencing data (https://zenodo.org/records/24914004) are available from the Zenodo repository.

## DECLARATIONS

### Ethics approval and consent to participate

The animal experiments from which the fecal samples analyzed here were derived were approved by the Animal Experimentation Committee of Kyoto University (approval number: Lif-K20021) and were performed in June 2020 and July 2022, as reported previously [59]. The present study used only archived DNA extracts and involved no additional use of live animals; accordingly, no new animal experimentation protocol was required.

## Consent for publication

Not applicable

## Abbreviations

CPR: Candidate Phyla Radiation
DDBJ: DNA Data Bank of Japan
DPANN: Diapherotrites, Parvarchaeota, Aenigmarchaeota, Nanoarchaeota, and Nanohaloarchaeota
MAG: Metagenome-assembled genome
OTU: Operational taxonomic unit
PCoA: Principal coordinate analysis
rRNA: Ribosomal RNA
SSU: Small subunit
*T_m_*: Melting temperature
ZOTU: Zero-radius operational taxonomic unit

