## Supplementary Information for "16S rRNA gene sequencing for high-resolution and broad-coverage profiling of prokaryotic diversity"

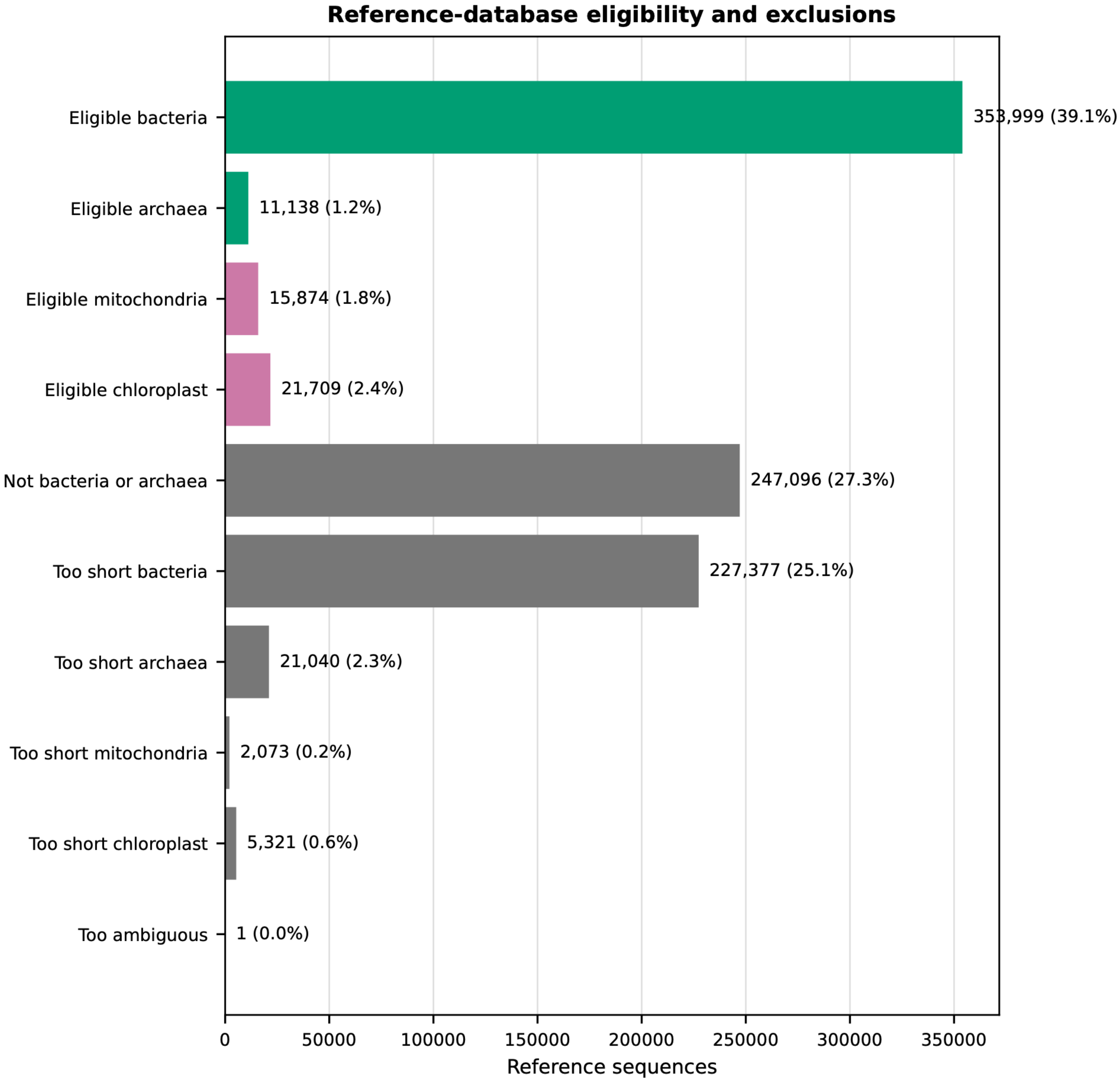


**Fig. S1** Categorization of SILVA database sequences. The numbers of bacterial and archaeal sequences with lengths of at least 1,425 nt are shown as eligible sequences for the taxonomic coverage analysis. The numbers of mitochondrial and chloroplast sequences used for the off-target coverage analysis are also shown.

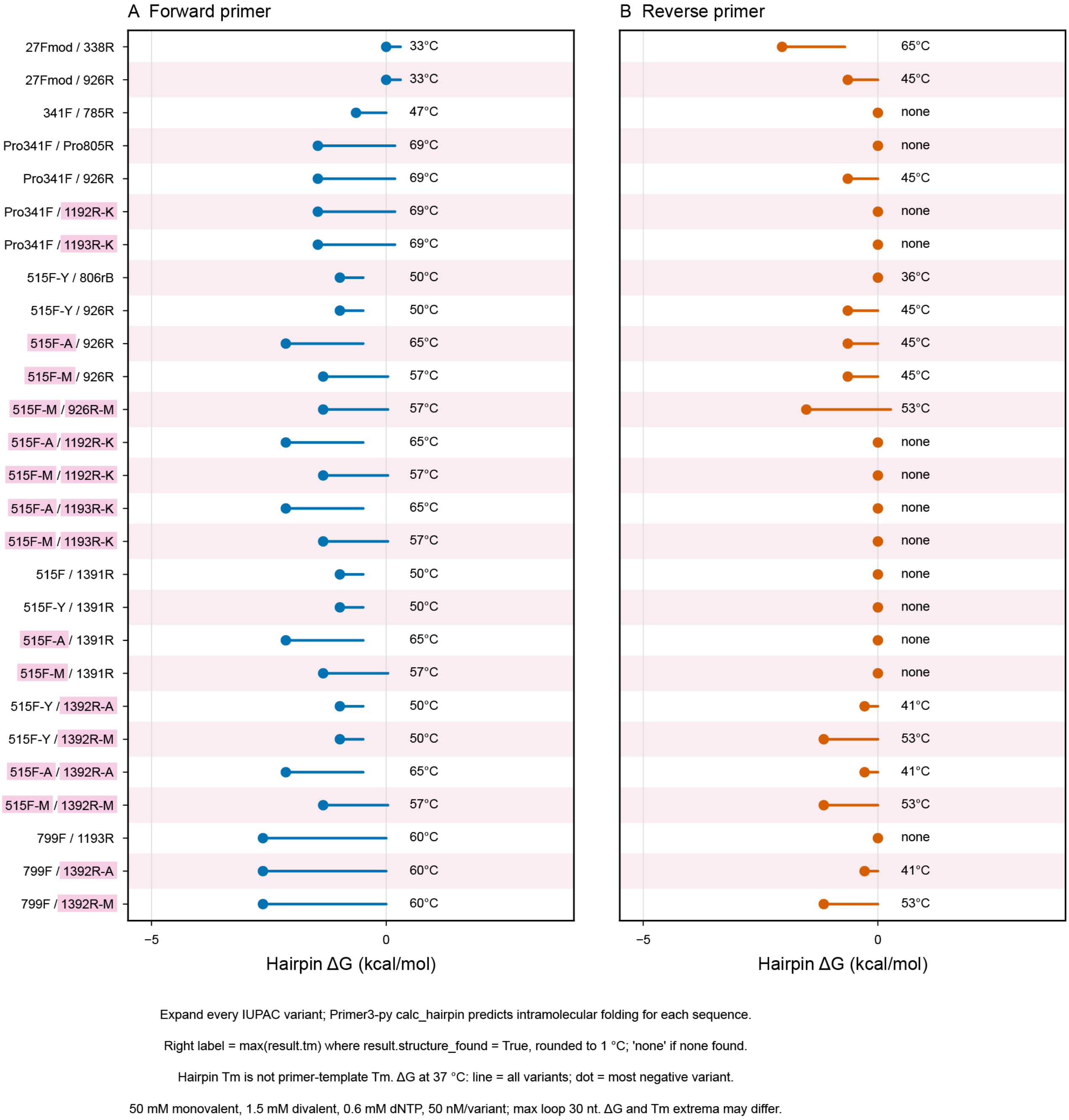



**Fig. S2** Evaluation of potential primer hairpin structures. For each primer, potential hairpin formation was evaluated for all nondegenerate variants using Primer3-py v2.3.0. The range of hairpin ΔG values at 37 °C is shown for each primer, with the most negative value indicated by a dot. The maximum predicted hairpin melting temperature (Tm) among variants forming a hairpin structure is also shown; “none” indicates that no hairpin structure was predicted.

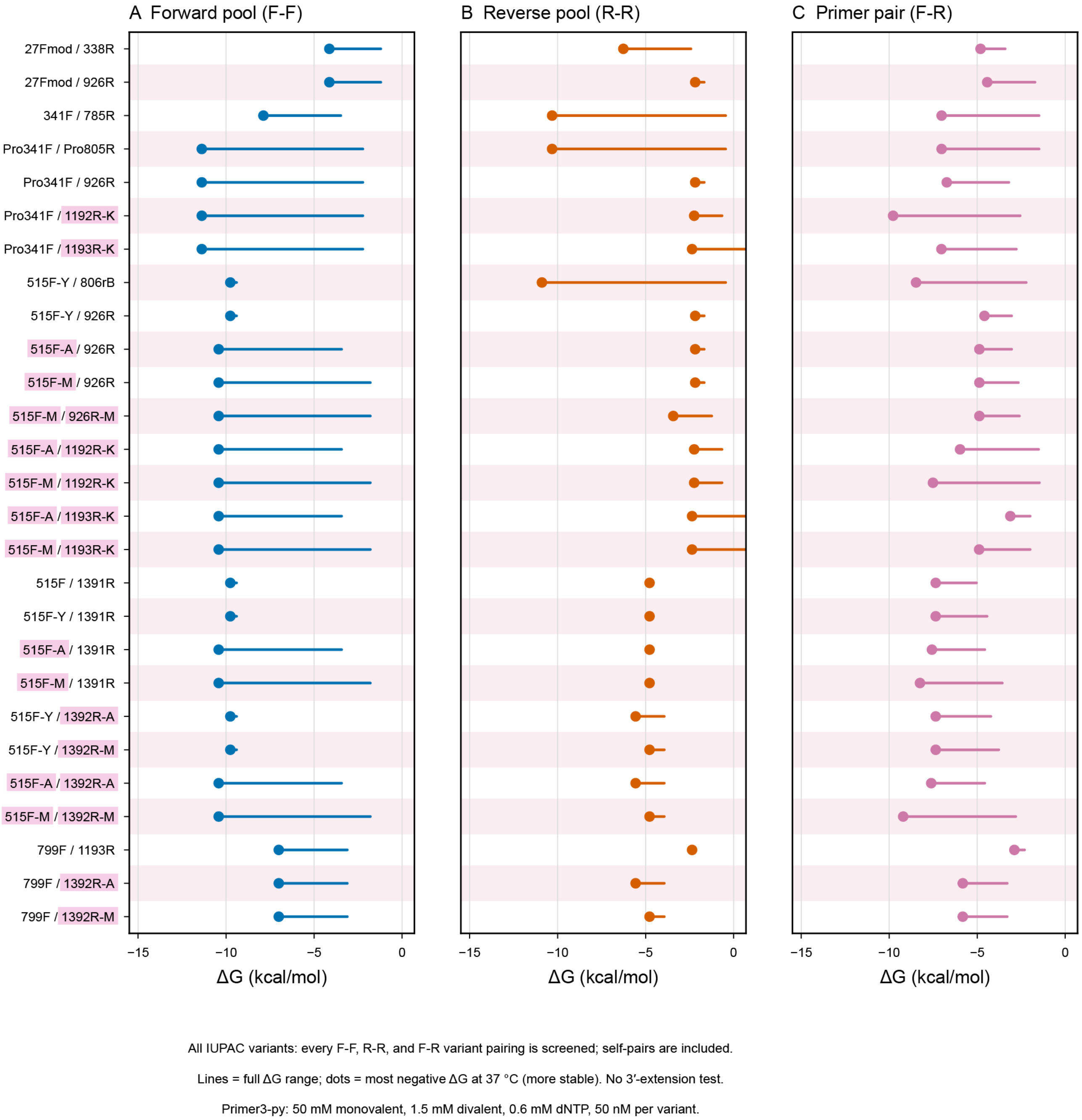


**Fig. S3** Evaluation of potential primer homodimerization and heterodimerization. **A** Potential forward-primer homodimerization. Dimerization within each forward-primer pool was evaluated for all unique pairs of nondegenerate variants, including identical-variant combinations, using primer3.calc_homodimer for identical variants and primer3.calc_heterodimer for distinct variants. The range of $\Delta G$ values at 37 °C is shown for each primer, with the most negative value indicated by a dot. **B** Potential reverse-primer homodimerization. Dimerization within each reverse-primer pool was evaluated in the same manner as for the forward primers. **C** Potential forward–reverse primer heterodimerization. Heterodimerization was evaluated for all combinations of forward- and reverse-primer variants using primer3.calc_heterodimer. The range of $\Delta G$ values at 37 °C is shown for each primer pair, with the most negative value indicated by a dot.

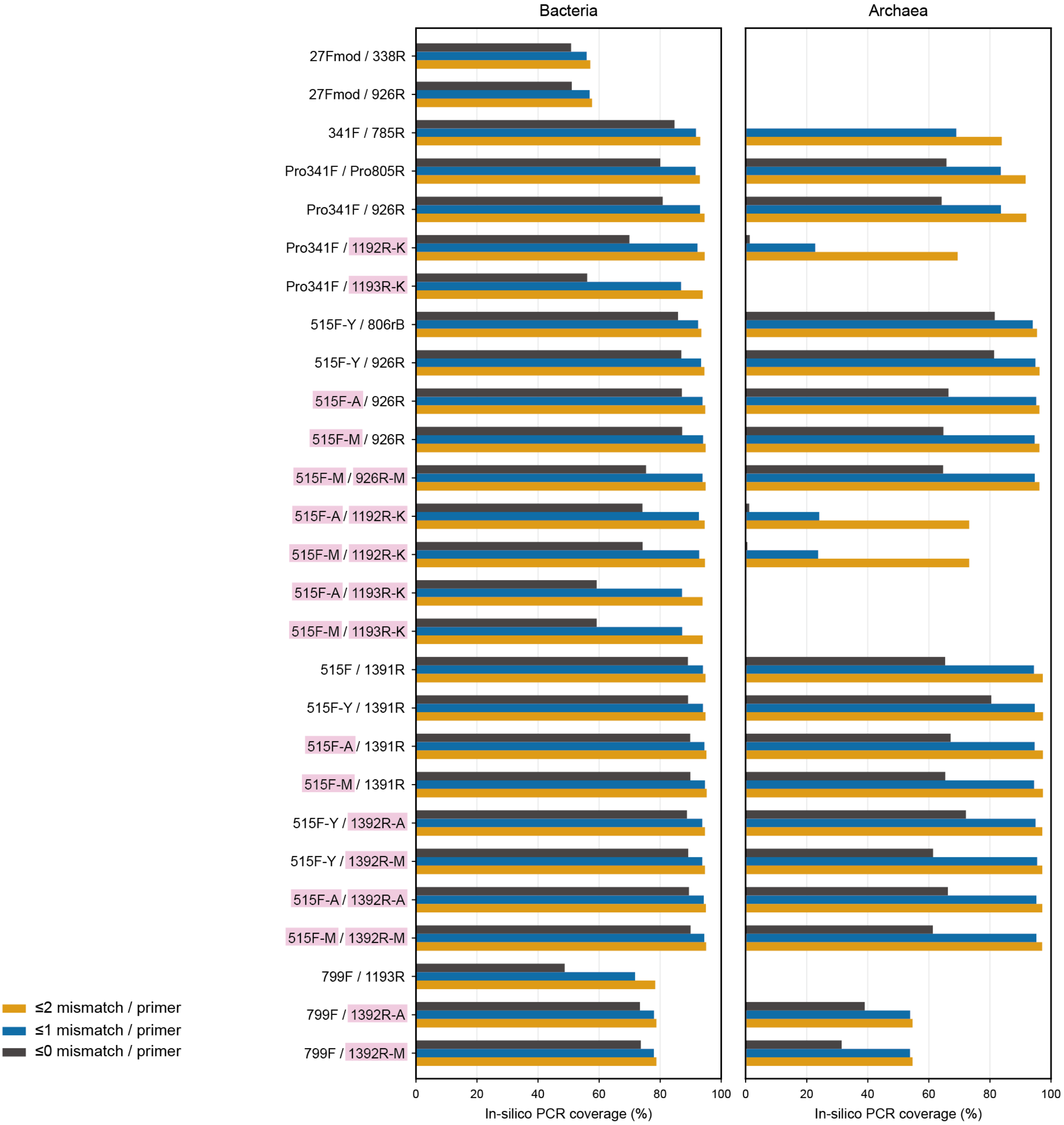


**Fig. S4** Detailed results on overall taxonomic coverage across Bacteria and Archaea. The taxonomic coverage of each primer pair was assessed by an *in silico* analysis of 353,999 bacterial and 11,138 archaeal sequences with ungapped lengths of ≥1,425 nt in the SILVA database. A reference sequence was considered covered when both primer-binding sites were present in the expected orientation, each primer contained no more than the specified number of mismatches, and the three 3′-terminal positions were perfectly matched. In addition to the results at the ≤1-mismatch-per-primer threshold shown in Figure 3, results at the 0- and ≤2-mismatch-per-primer thresholds are shown. Primers designed in this study are highlighted.

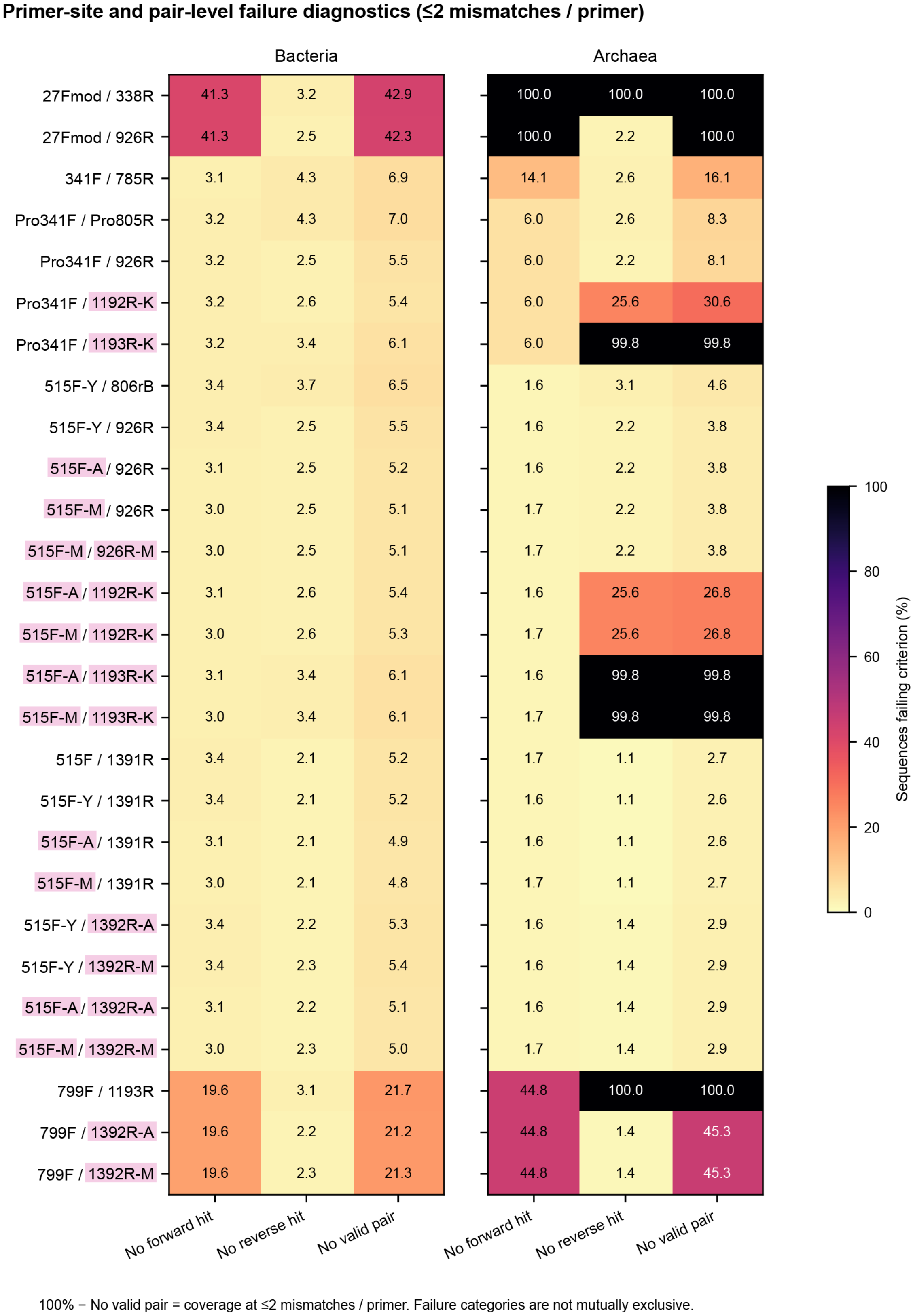


**Fig. S5** Primer-site and pair-level failure diagnostics. The proportion of the bacterial and archaeal sequences for which the primer binding site were not detected in an *in silico* analysis of the SILVA database is shown for each primer pair. The failure of forward primer site detection, that of reverse primer site selection, and that of either primer detection are separately shown. The primer site detection is judged based on the ≤2-mismatch-per-primer threshold setting.

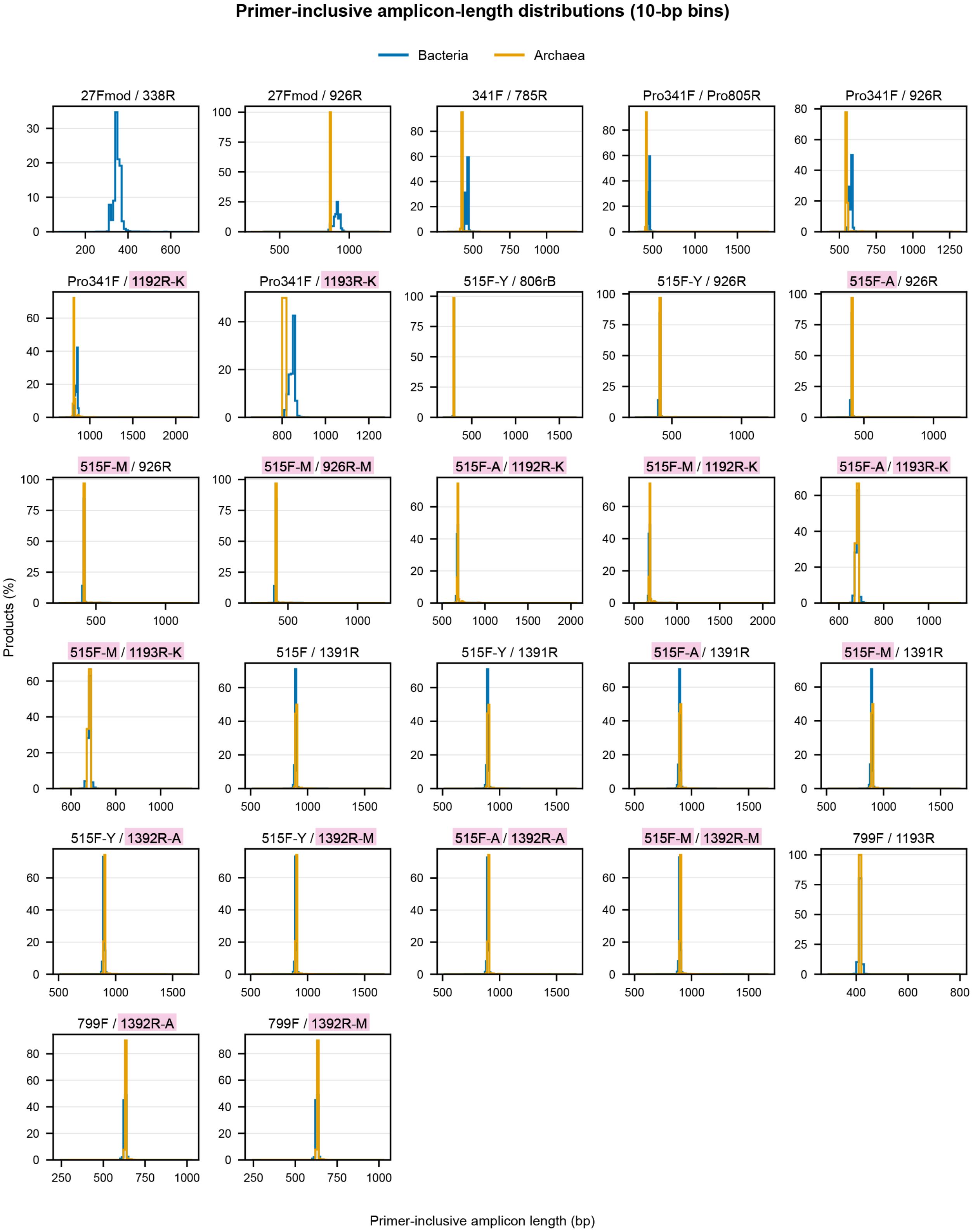


**Fig. S6** Length variation in primer-inclusive amplicon sequences for all the examined primer pair. For each primer pair, the distribution of PCR amplicon lengths including primer sequences was calculated separately for *Bacteria* and *Archaea* based on an *in silico* analysis of the SILVA database.

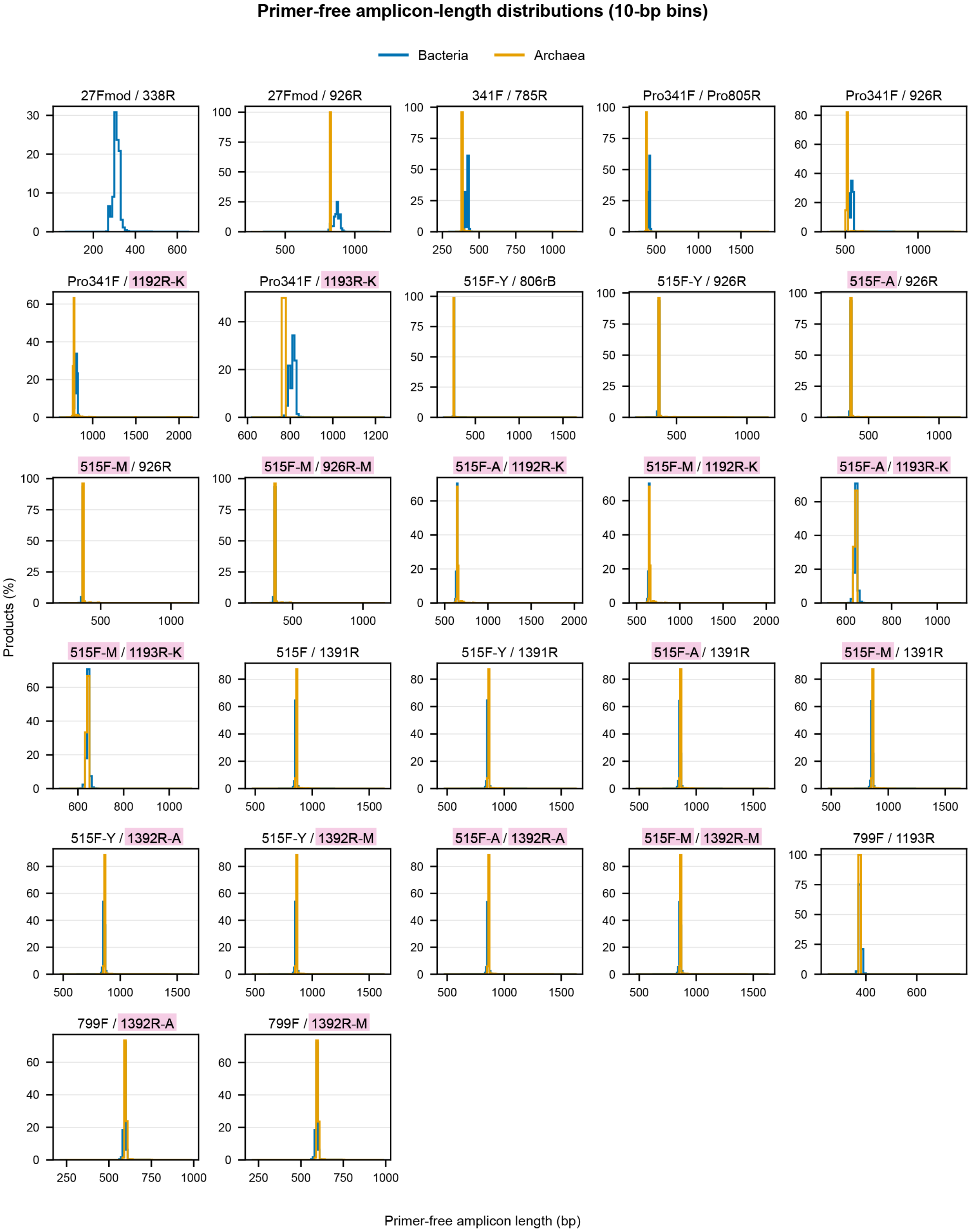


**Fig. S7** Length variation in primer-free amplicon sequences for all the examined primer pair. For each primer pair, the distribution of PCR amplicon lengths excluding primer sequences was calculated separately for *Bacteria* and *Archaea* based on an *in silico* analysis of the SILVA database.

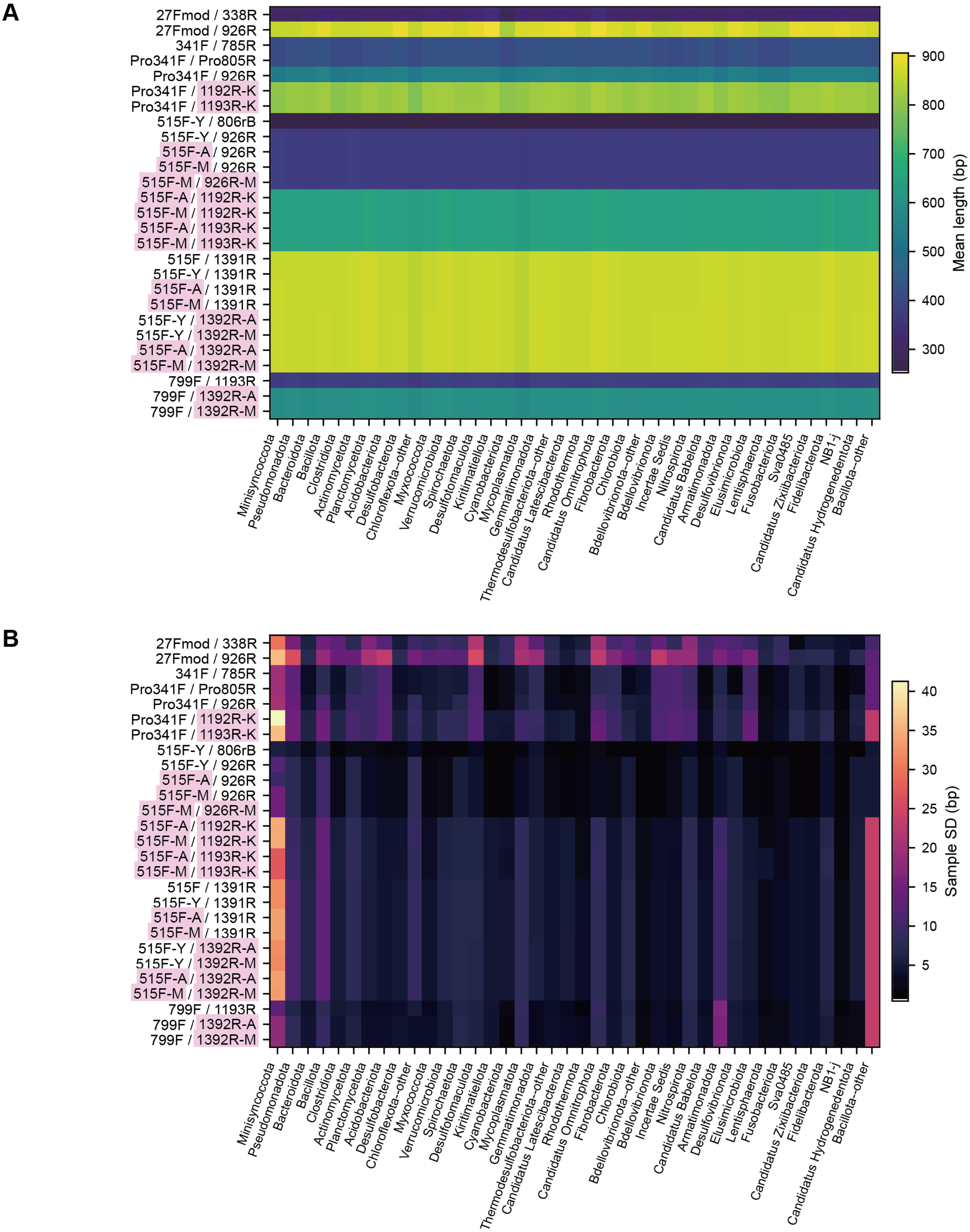


**Fig. S8** Length variation in primer-free amplicon sequences within each bacterial phylum. For each combination of primer pair and bacterial phylum, the mean (**A**) and standard deviation (**B**) of primer-free amplicon lengths were calculated based on an *in silico* analysis of the SILVA database.

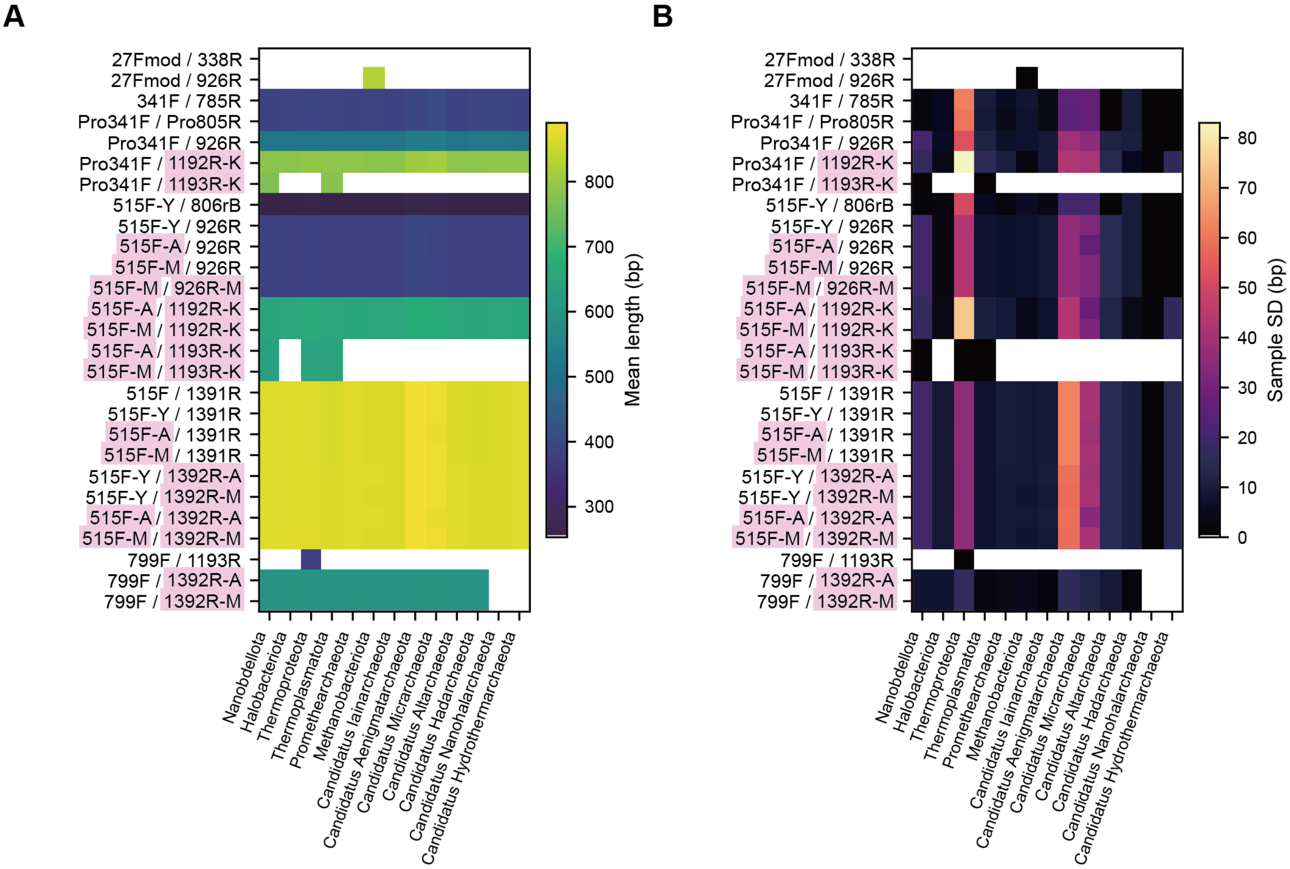



**Fig. S9** Length variation in primer-free amplicon sequences within each archaeal phylum. For each combination of primer pair and archaeal phylum, the mean (**A**) and standard deviation (**B**) of primer-free amplicon lengths were calculated based on an *in silico* analysis of the SILVA database.

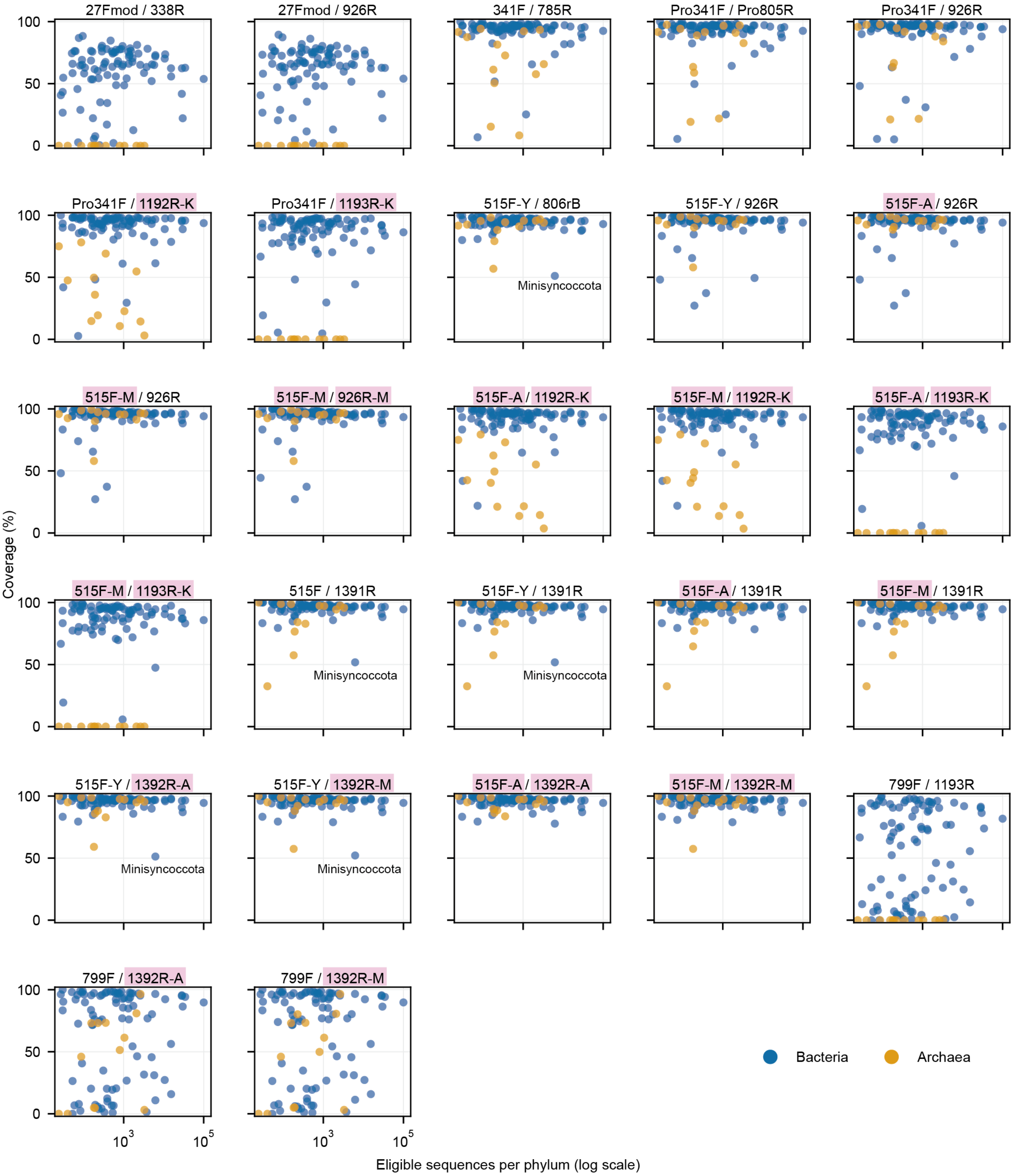



**Fig. S10** Phylum-level taxonomic coverage for all primer pairs examined. For each bacterial and archaeal phylum, the coverage of each primer pair was assessed by an *in silico* analysis of the SILVA database. The number of eligible SILVA reference sequences per phylum and the coverage at the ≤1-mismatch-per-primer threshold are shown on the horizontal and vertical axes, respectively. Primers designed in this study are highlighted.

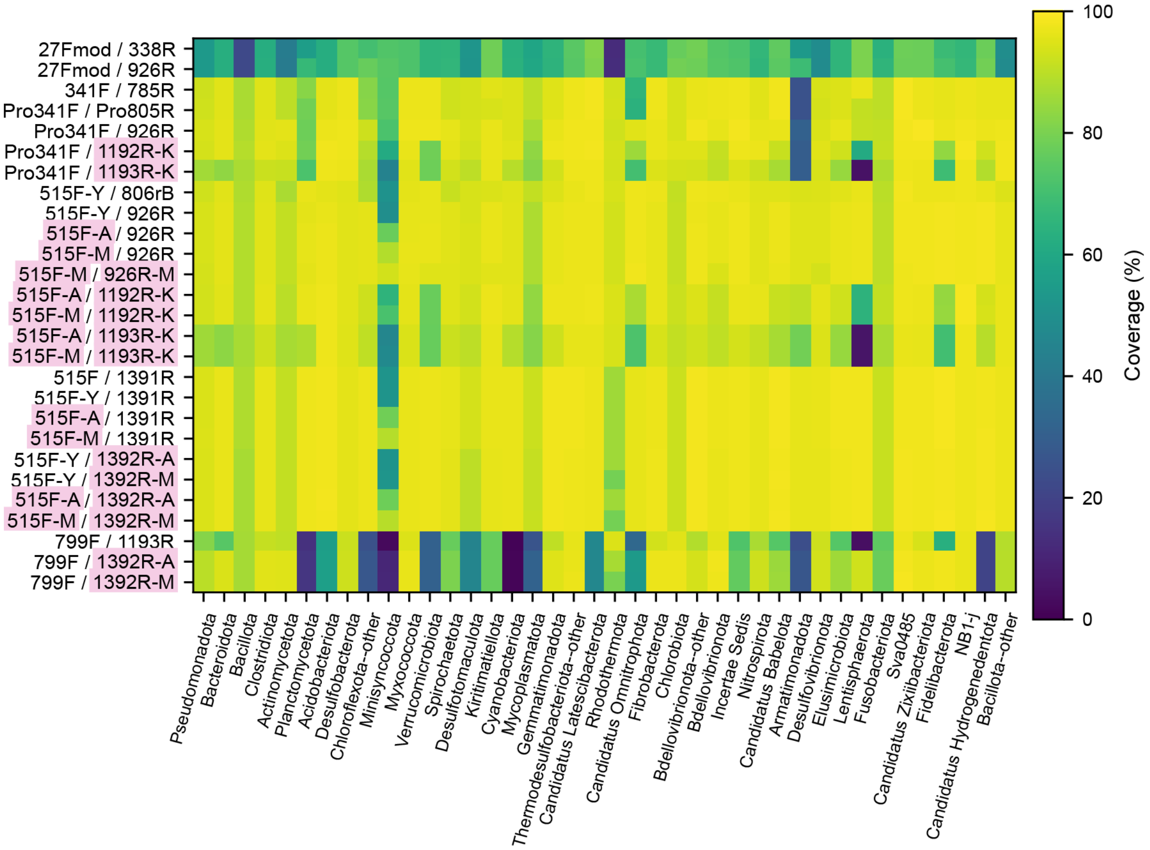


**Fig. S11** Detailed results of taxonomic coverage for each bacterial phylum. For each primer pair and bacterial phylum, taxonomic coverage was assessed by an *in silico* analysis of the SILVA database. Coverage was calculated at the ≤1-mismatch-per-primer threshold. Primers designed in this study are highlighted.

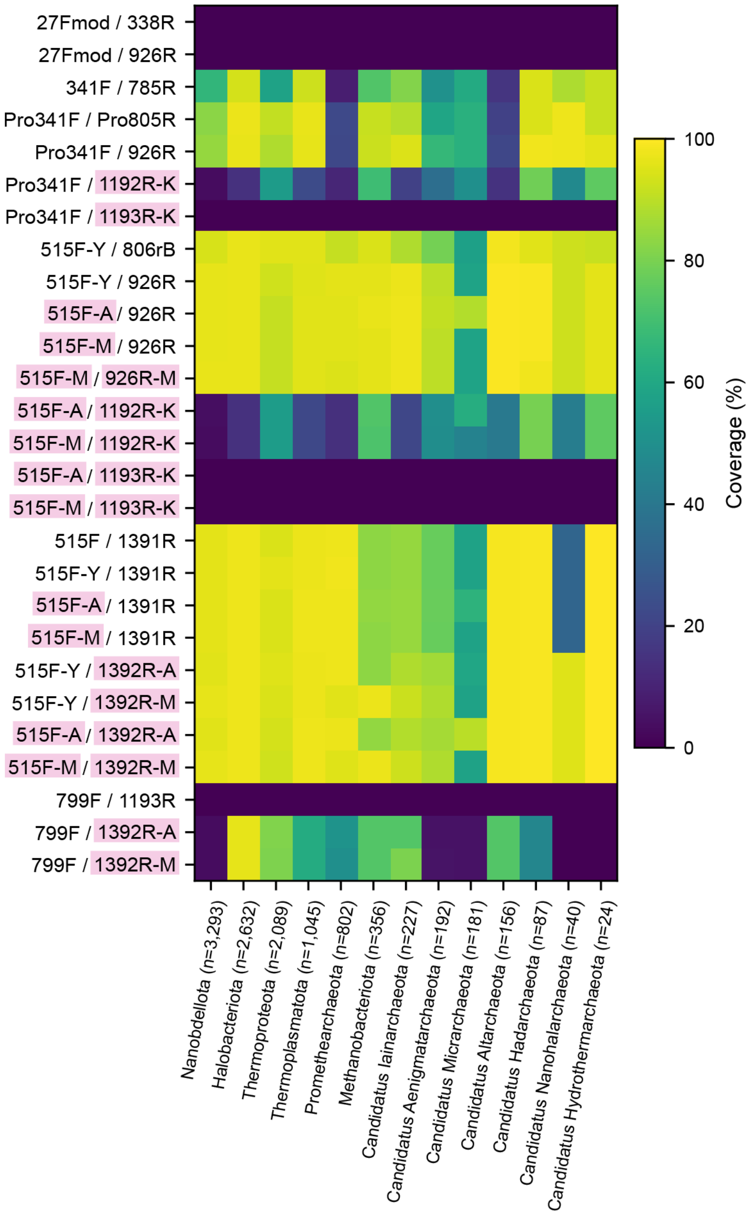


**Fig. S12** Detailed results of taxonomic coverage for each archaeal phylum. For each primer pair and archaeal phylum, taxonomic coverage was assessed by an *in silico* analysis of the SILVA database. Coverage was calculated at the ≤1-mismatch-per-primer threshold. Primers designed in this study are highlighted.

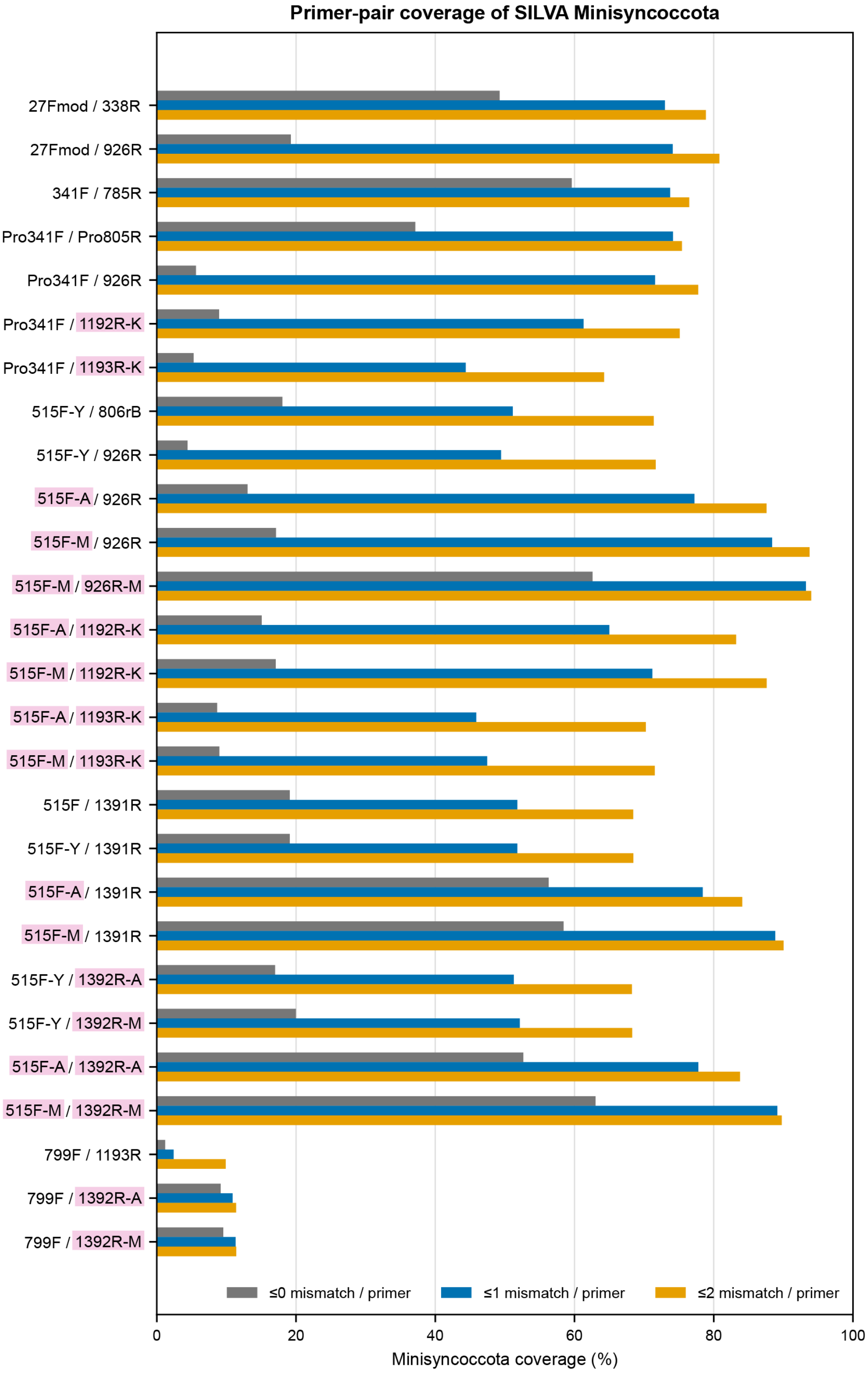


**Fig. S13** Taxonomic coverage for the bacterial phylum *Minisyncoccota*. The taxonomic coverage of each primer pair was assessed by an *in silico* analysis of 6,205 *Minisyncoccota* sequences with ungapped lengths of ≥1,425 nt in the SILVA database. A reference sequence was considered covered when both primer-binding sites were present in the expected orientation, each primer contained no more than the specified number of mismatches, and the three 3′-terminal positions were perfectly matched. Results at the 0-, ≤1-, and ≤2-mismatch-per-primer thresholds are shown. Primers designed in this study are highlighted.

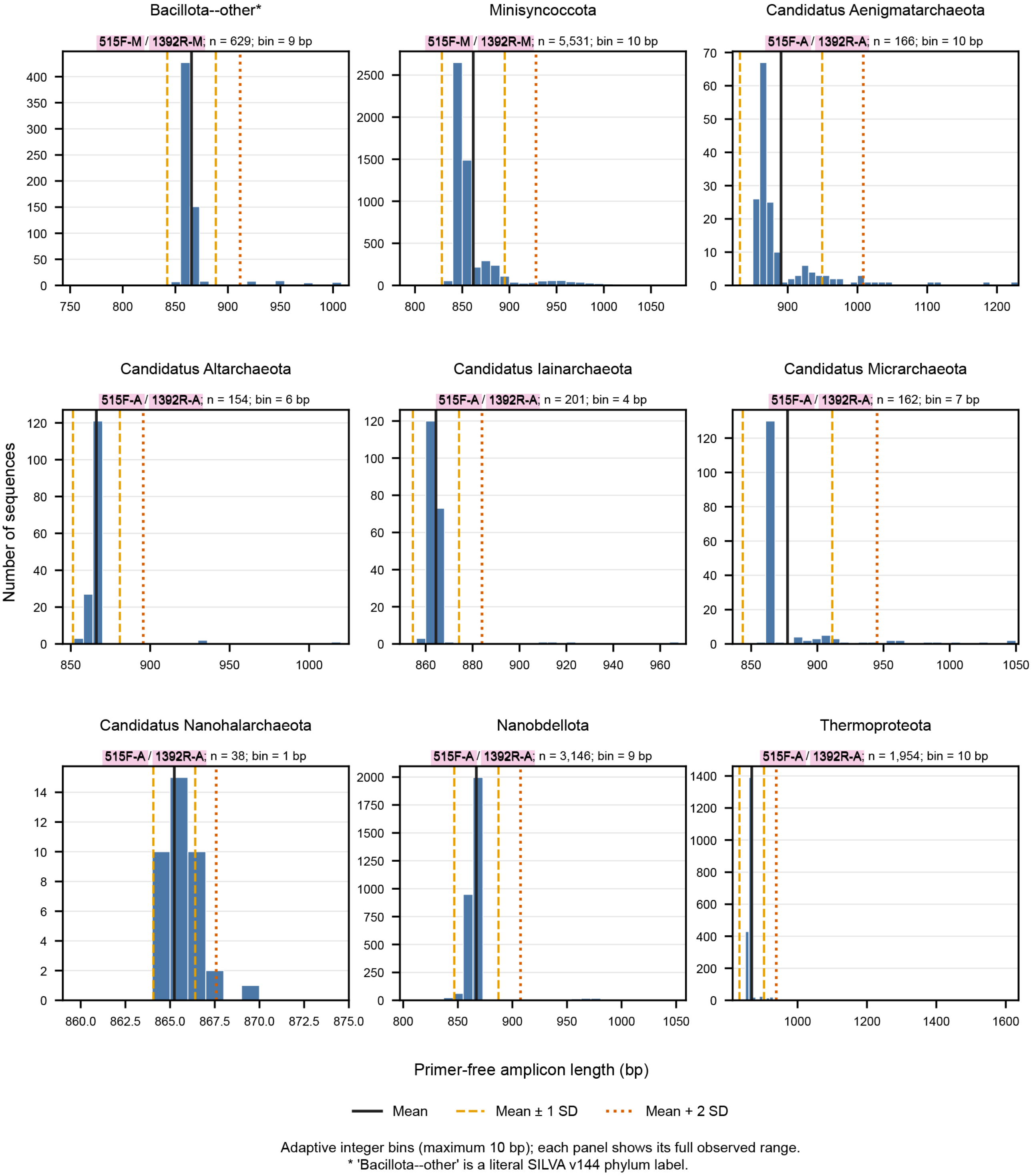



**Fig. S14** Phyla with high amplicon length variation. For the bacterial and archaeal phyla with relatively high variation (standard deviation; SD) in amplicon length (Figs. S8–9), the histogram of primer-free amplicon length is shown. The 1 SD and 2 SD ranges are shown by dashed lines.

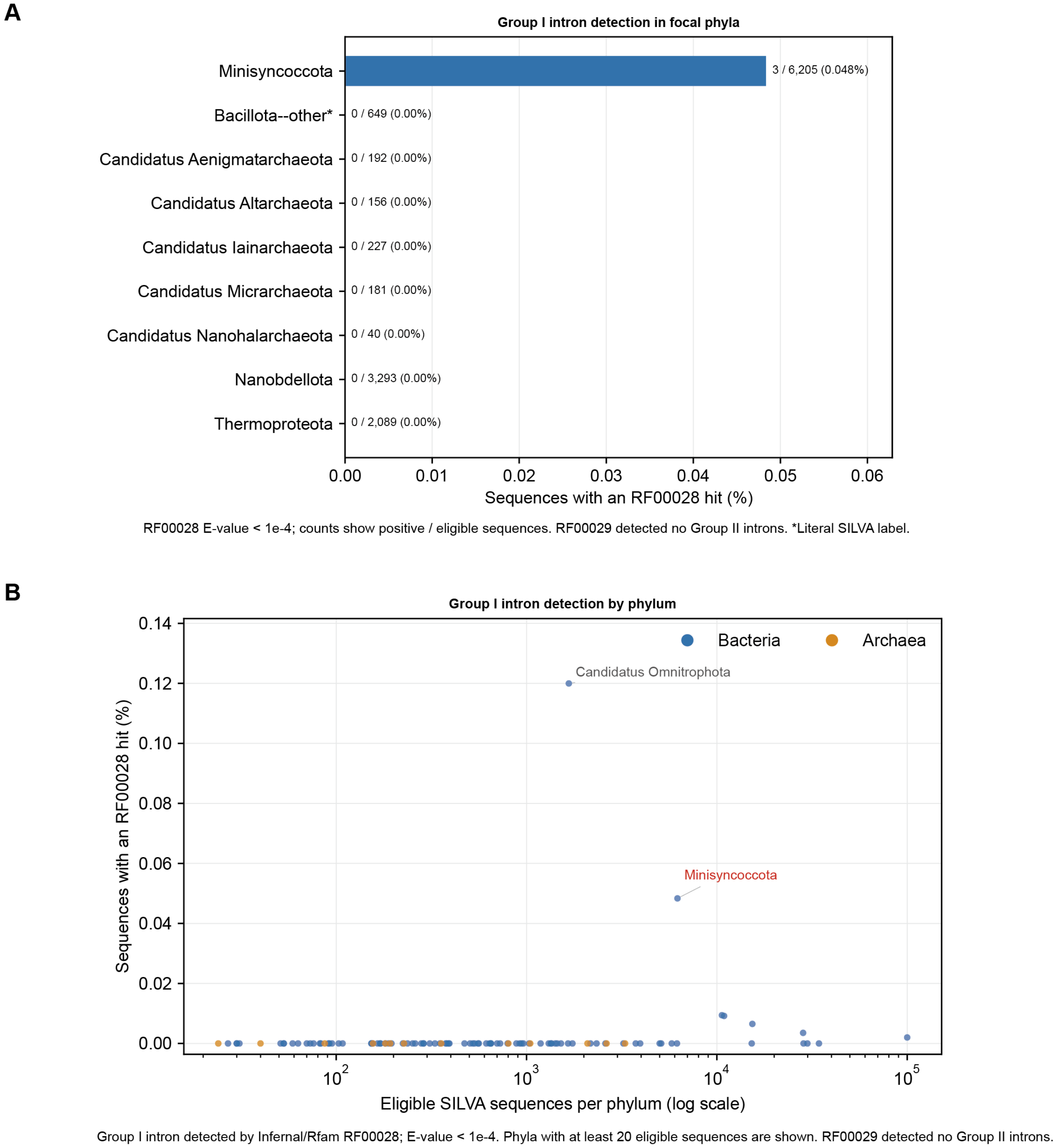


**Fig. S15** Exploration of group-I intron sequences within the 16S rRNA gene. **A** Exploration across phyla with relatively high variation in amplicon length. For the bacterial and archaeal phyla examined in Figure S14, the presence of group-I intron sequences was analyzed *in silico* using Infernal v1.1.5 with the Intron_gpI model (RF00028) from Rfam v15.1. **B** Exploration across all eligible bacterial and archaeal sequences. For each phylum, the proportion of sequences containing group-I introns is shown, with the number of eligible sequences indicated on the horizontal axis. Note that group-II introns, assessed using the Intron_gpII model (RF00029) from Rfam v15.1, were not detected in any of the 365,137 eligible prokaryotic 16S rRNA sequences examined.

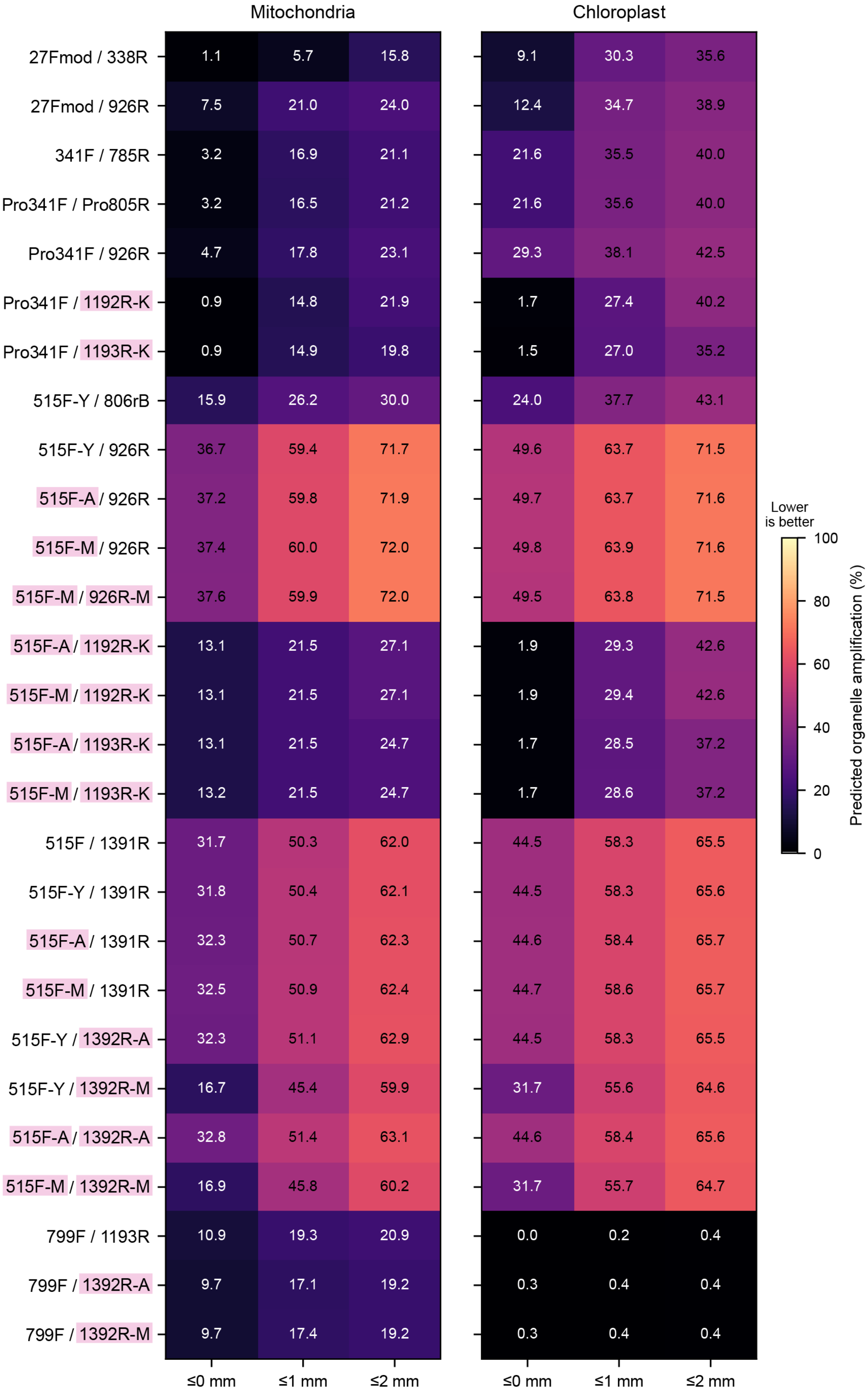


**Fig. S16** Off-target coverage of mitochondrial and chloroplast sequences. For each primer pair, off-target coverage was assessed *in silico* using 15,874 mitochondrial and 21,709 chloroplast sequences in the SILVA database. Results at the 0-, ≤1-, and ≤2-mismatch-per-primer thresholds are shown. Primers designed in this study are highlighted.

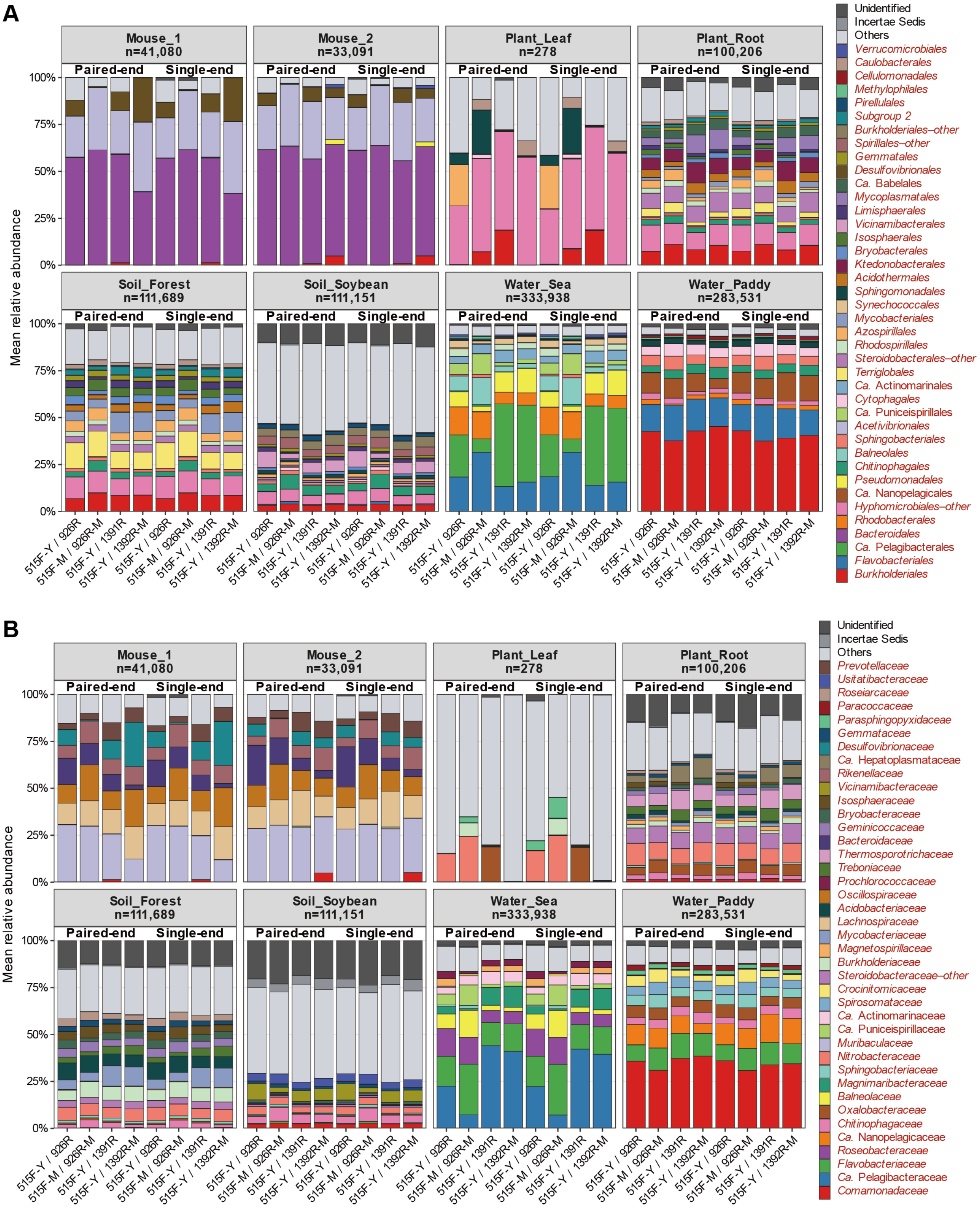


**Fig. S17** Order- and family-level compositions of prokaryotes in diverse ecosystem samples. **A** Order-level compositions. For each of the four primer pairs examined in the experimental assay (515F-Y/926R, 515F-M/926R-M, 515F-Y/1391R, and 515F-Y/1392R-M), the order-level compositions of paired-end and forward-only single-end reads are shown for each of the animal-associated, plant-associated, soil, and aquatic microbiome samples. For each of the eight samples, the sequencing reads were rarefied to the minimum read count across 24 profiles (four primer pairs × three technical replicates × two workflows) to its minimum read count indicated in each panel.

Due to the high proportions of chloroplast and mitochondrial reads (Fig. 6A), the number of prokaryotic reads retained after rarefaction was only 278 for the plant leaf sample. **B** Family-level compositions.

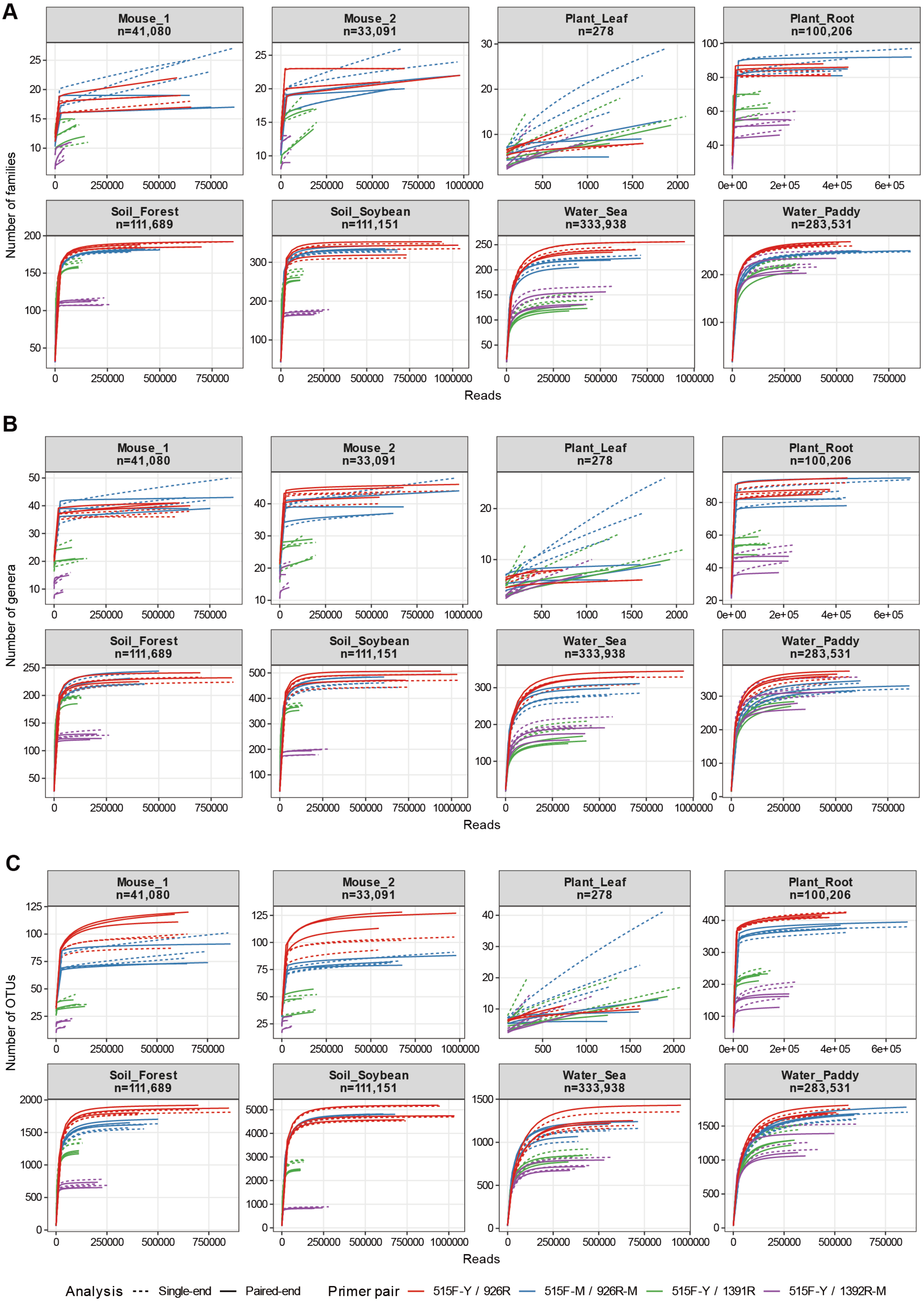



**Fig. S18** Relationship between the number of sequencing reads and taxonomic richness. **A** Family-level analysis. **B** Genus-level analysis. **C** OTU-level analysis.

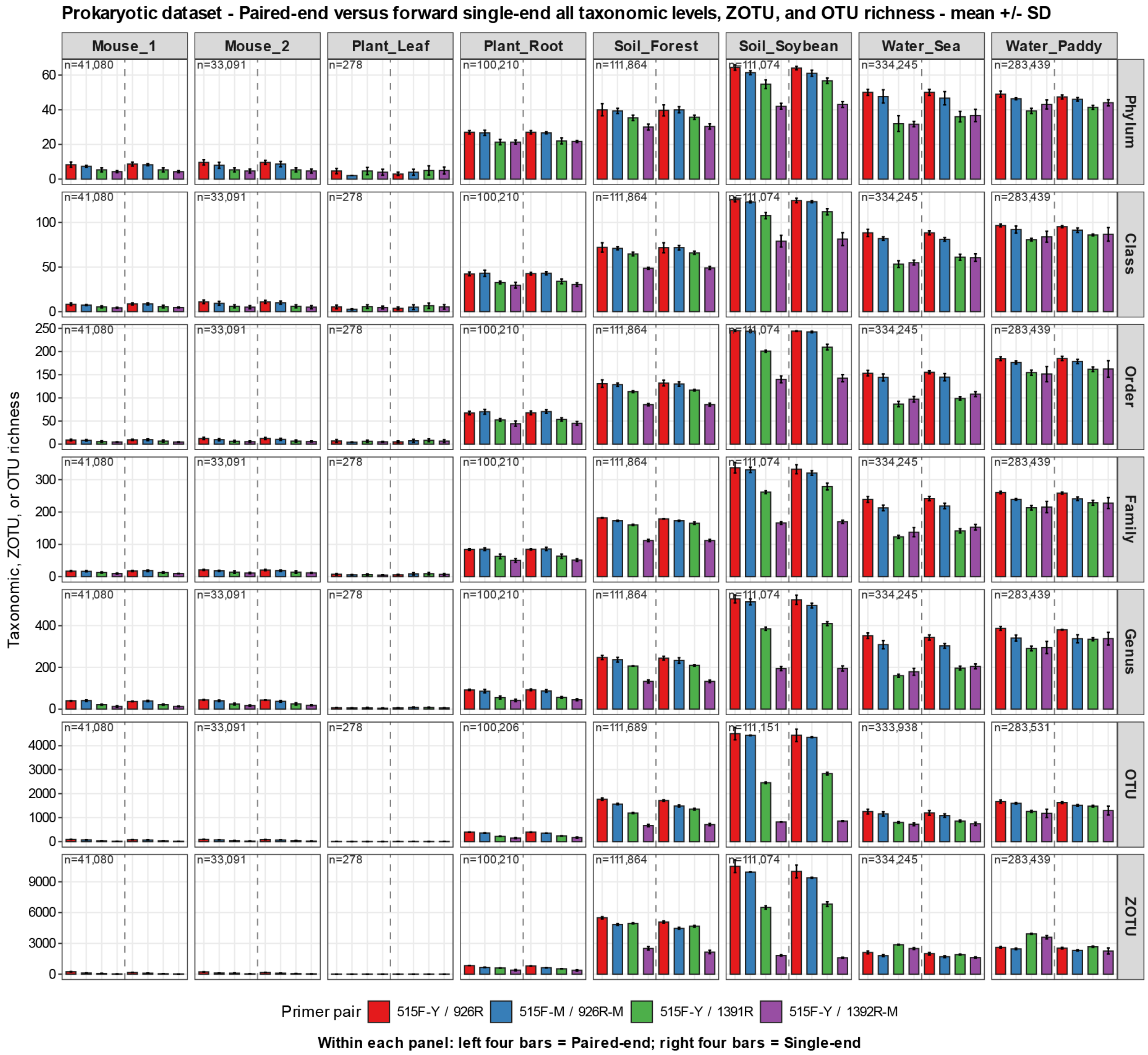


**Fig. S19** Prokaryotic taxonomic richness in the sequencing data. For each of the four primer pairs examined in the experimental assay (515F-Y/926R, 515F-M/926R-M, 515F-Y/1391R, and 515F-Y/1392R-M), the numbers of detected prokaryotic taxa, OTUs, and ZOTUs are shown respectively for the paired-end and forward-only single-end datasets. For each of the eight samples, the sequencing reads were rarefied to the minimum read count across 24 profiles (four primer pairs × three technical replicates × two workflows) to its minimum read count indicated in each panel. Due to the high proportions of chloroplast and mitochondrial reads, the number of prokaryotic reads retained after rarefaction was only 278 for the plant leaf sample. Mean taxonomic richness across three technical replicates is shown with error bar representing standard deviation.

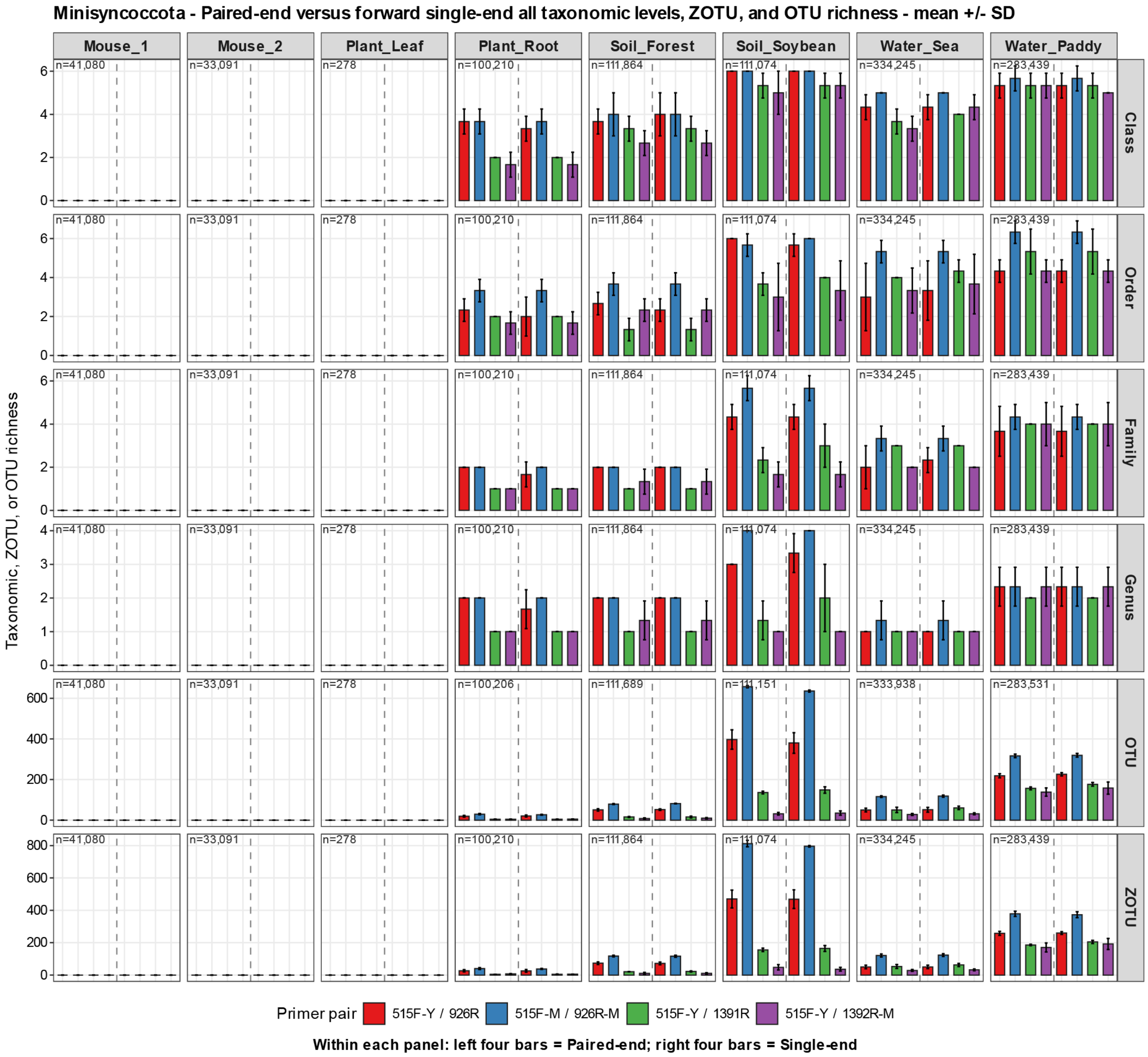


**Fig. S20** *Minisyncoccota* taxonomic richness in the sequencing data. For each of the four primer pairs examined in the experimental assay (515F-Y/926R, 515F-M/926R-M, 515F-Y/1391R, and 515F-Y/1392R-M), the numbers of detected *Minisyncoccota* taxa, OTUs, and ZOTUs are shown respectively for the paired-end and forward-only single-end datasets. For each of the eight samples, the sequencing reads were rarefied to the minimum read count across 24 profiles (four primer pairs × three technical replicates × two workflows) to its minimum read count indicated in each panel. Due to the high proportions of chloroplast and mitochondrial reads, the number of prokaryotic reads retained after rarefaction was only 278 for the plant leaf sample. Mean taxonomic richness across three technical replicates is shown with error bar representing standard deviation. No *Minisyncoccota* OTU was detected for the mouse fecal and plant-leaf samples.

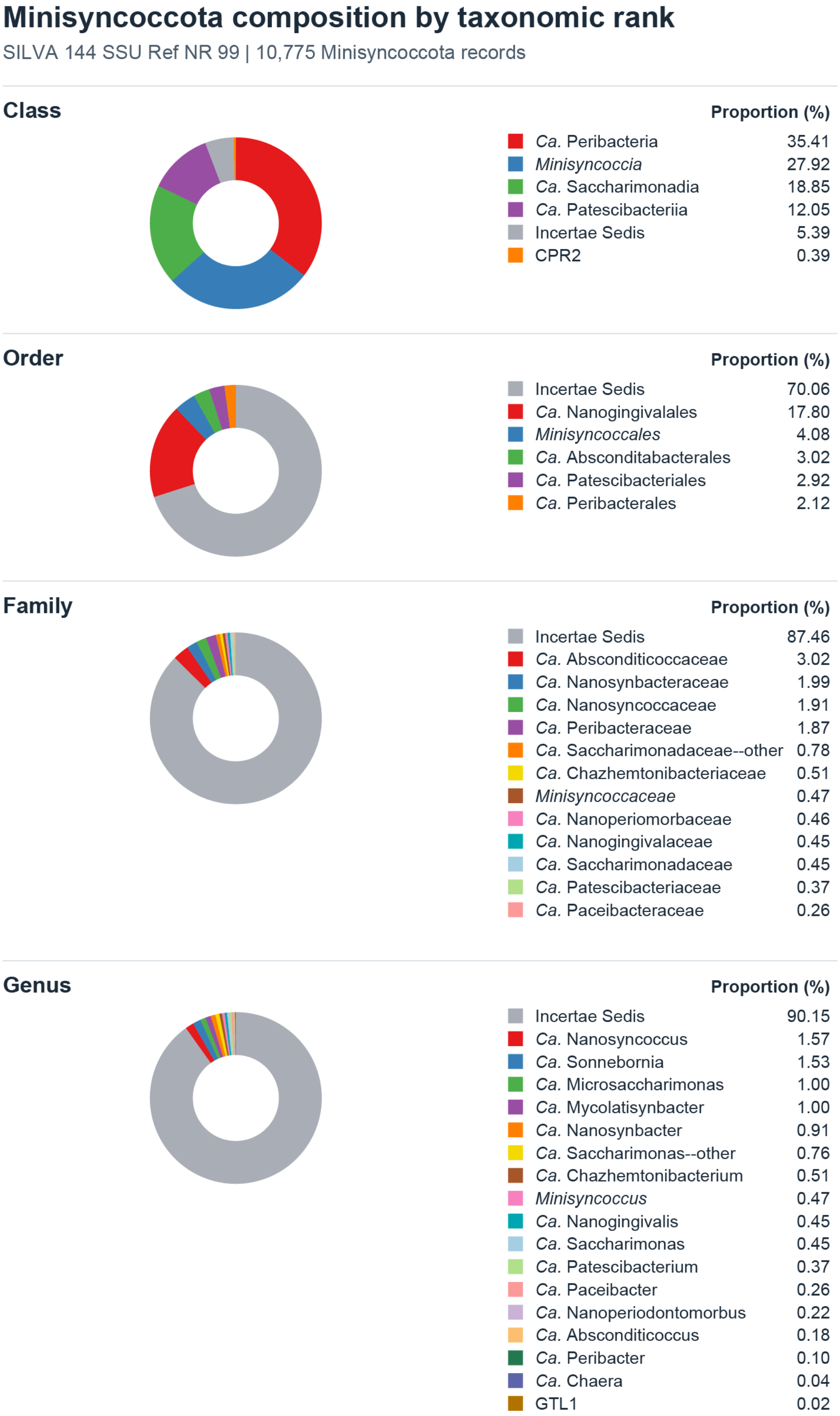


**Fig. S21** Composition of *Minisyncoccota* sequences in the SILVA database. At each rank, the proportion of sequences belonging to each taxon was calculated across the 10,775 *Minisyncoccota* sequences.

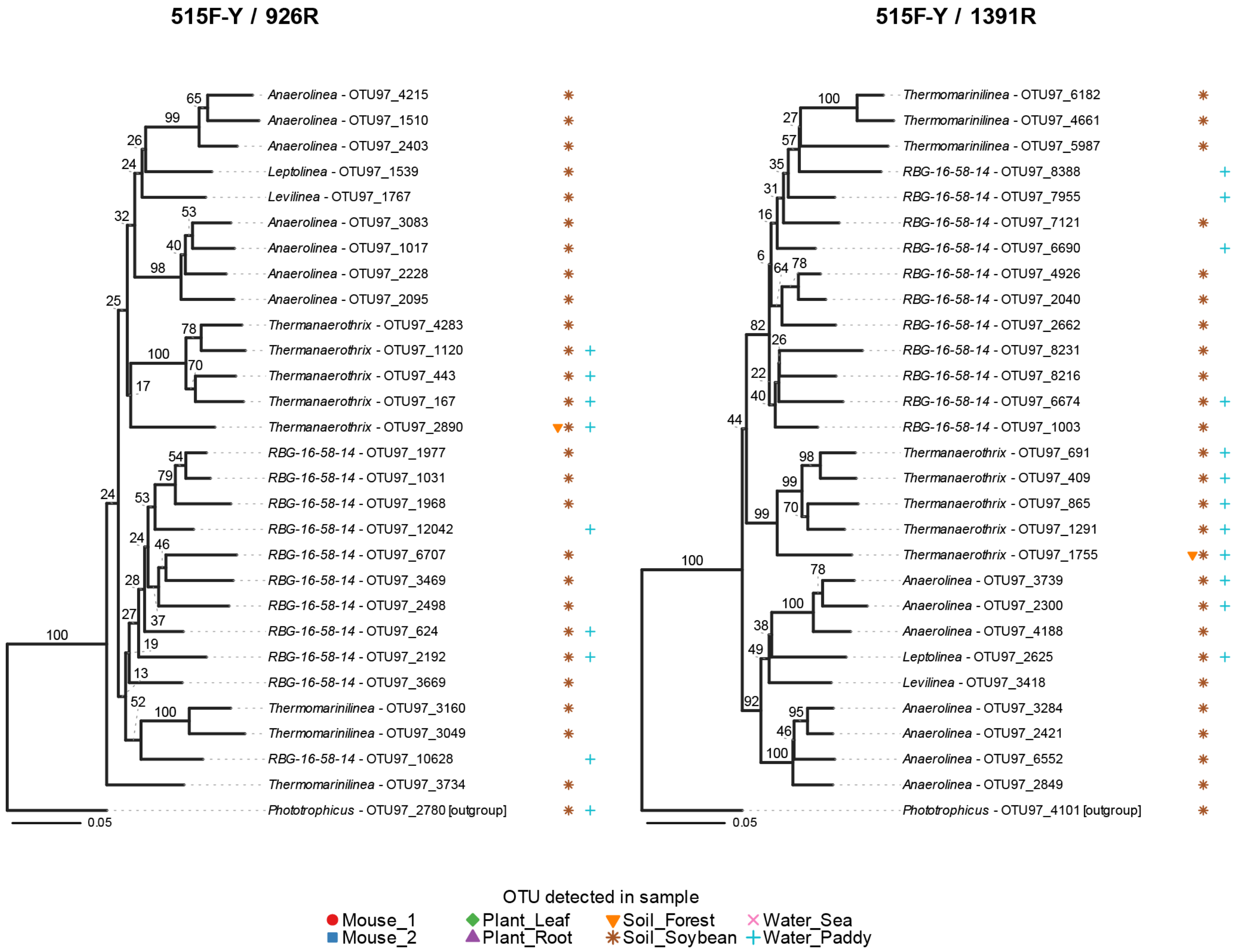


**Fig. S22** Phylogenetic resolution of *Anaerolineaceae*. The neighbor-joining trees based on the V4–V5 (515F-Y/926R) and V4–V8 (515F-Y/1391R) sequencing datasets are shown. Each tree included one *Phototrophicus*-affiliated OTU as the outgroup. Branch support was evaluated based on 1,000 bootstrap replicates.

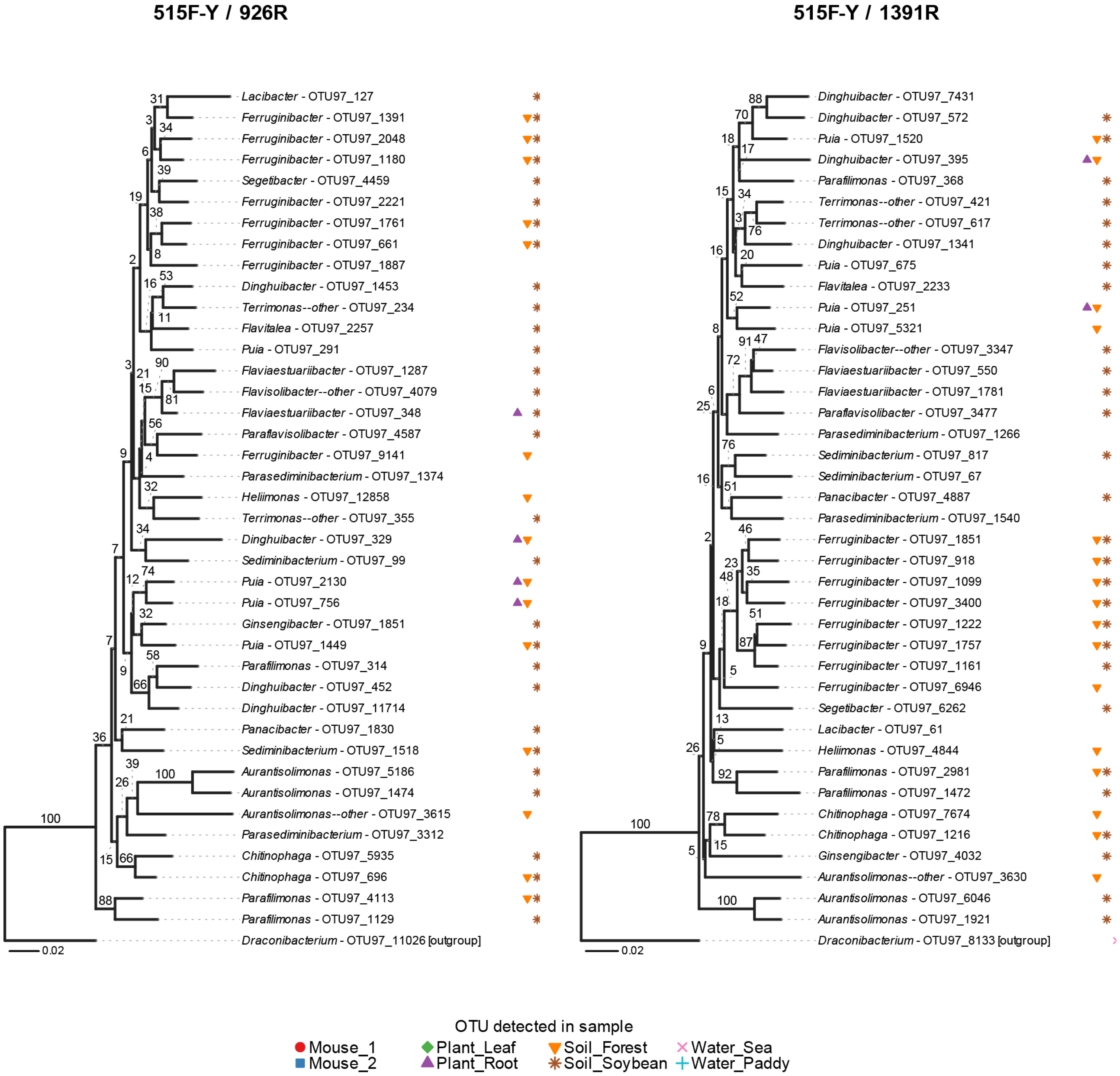


**Fig. S23** Phylogenetic resolution of *Chitinophagaceae*. The neighbor-joining trees based on the V4–V5 (515F-Y/926R) and V4–V8 (515F-Y/1391R) sequencing datasets are shown. Each tree included one *Draconibacterium*-affiliated OTU as the outgroup. Branch support was evaluated based on 1,000 bootstrap replicates.

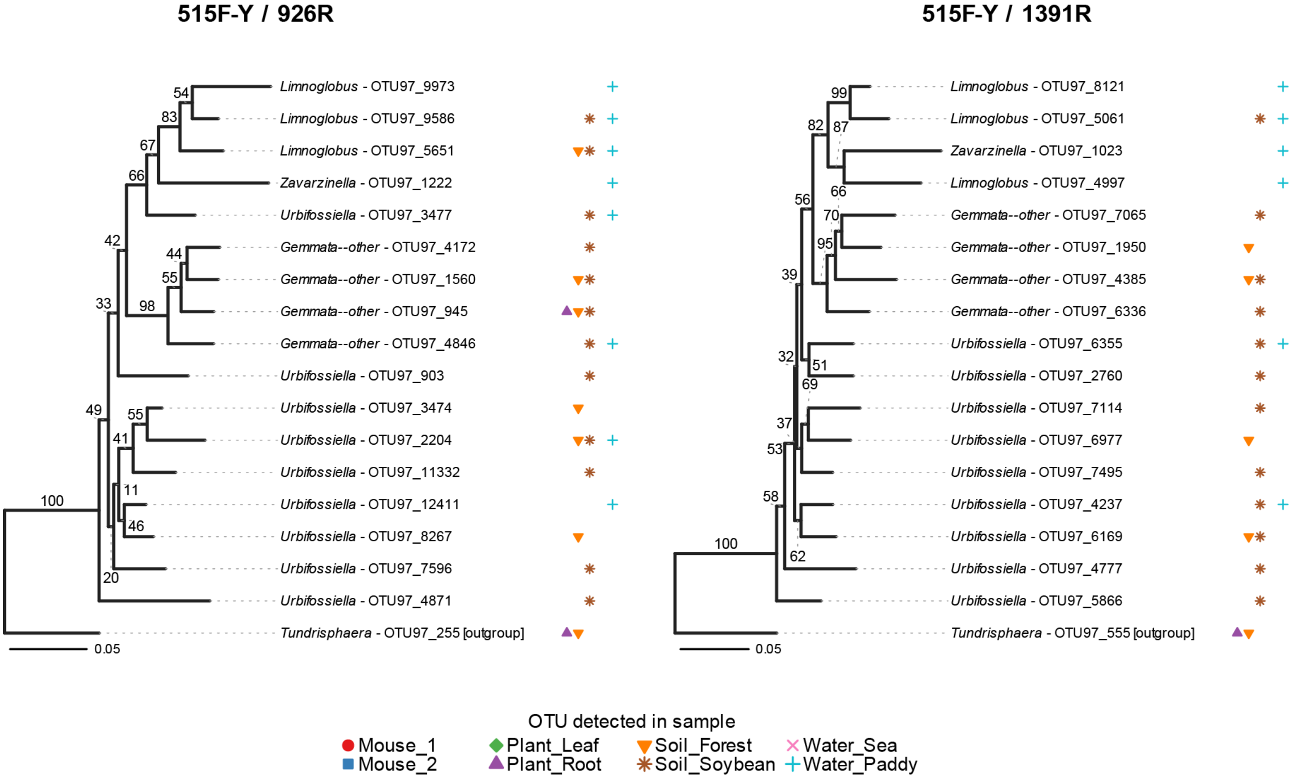


**Fig. S24** Phylogenetic resolution of *Gemmataceae*. The neighbor-joining trees based on the V4–V5 (515F-Y/926R) and V4–V8 (515F-Y/1391R) sequencing datasets are shown. Each tree included one *Tundrisphaera*-affiliated OTU as the outgroup. Branch support was evaluated based on 1,000 bootstrap replicates.

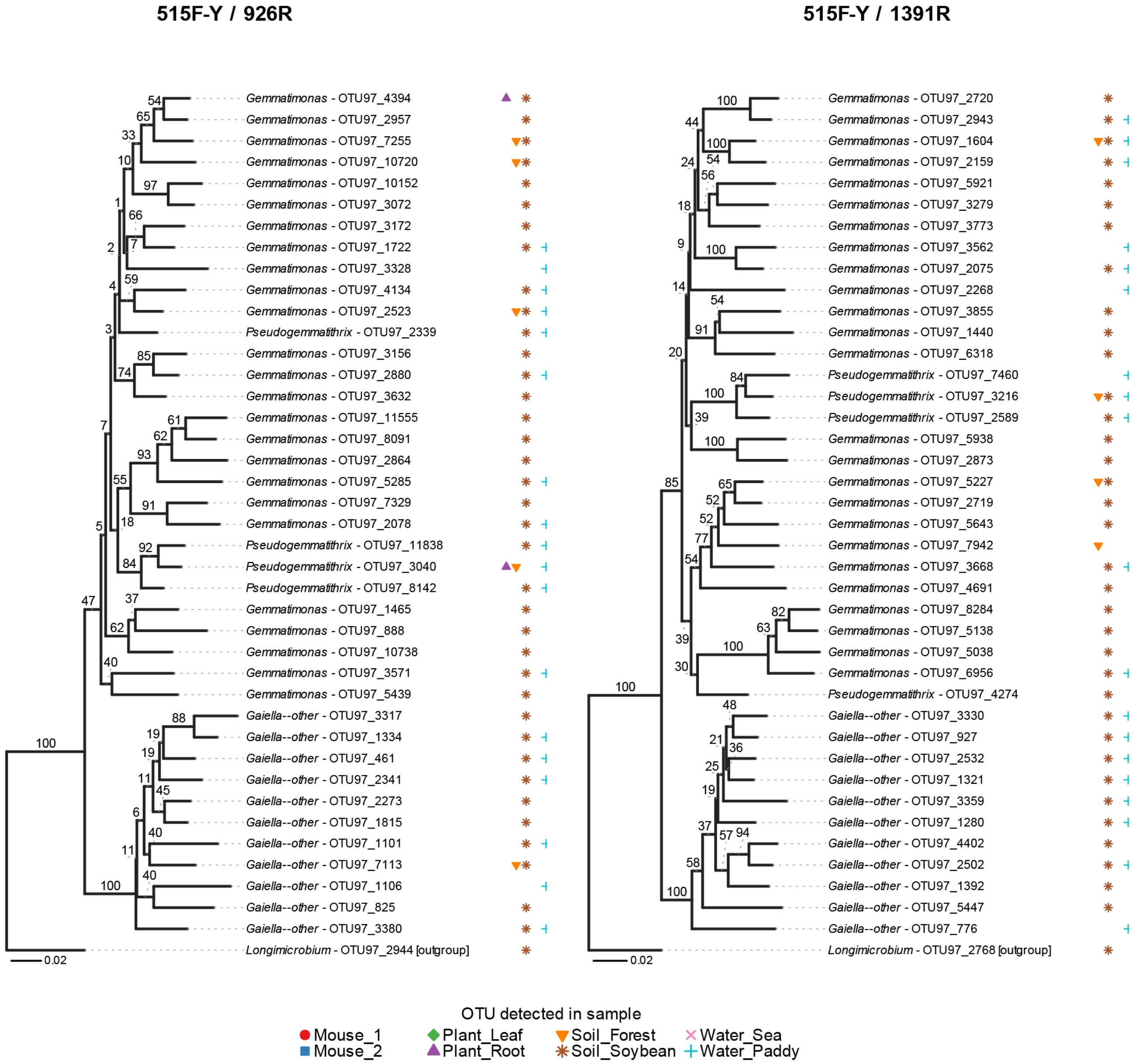


**Fig. S25** Phylogenetic resolution of *Gemmatimonadaceae*. The neighbor-joining trees based on the V4–V5 (515F-Y/926R) and V4–V8 (515F-Y/1391R) sequencing datasets are shown. Each tree included one *Longimicrobium*-affiliated OTU as the outgroup. Branch support was evaluated based on 1,000 bootstrap replicates.

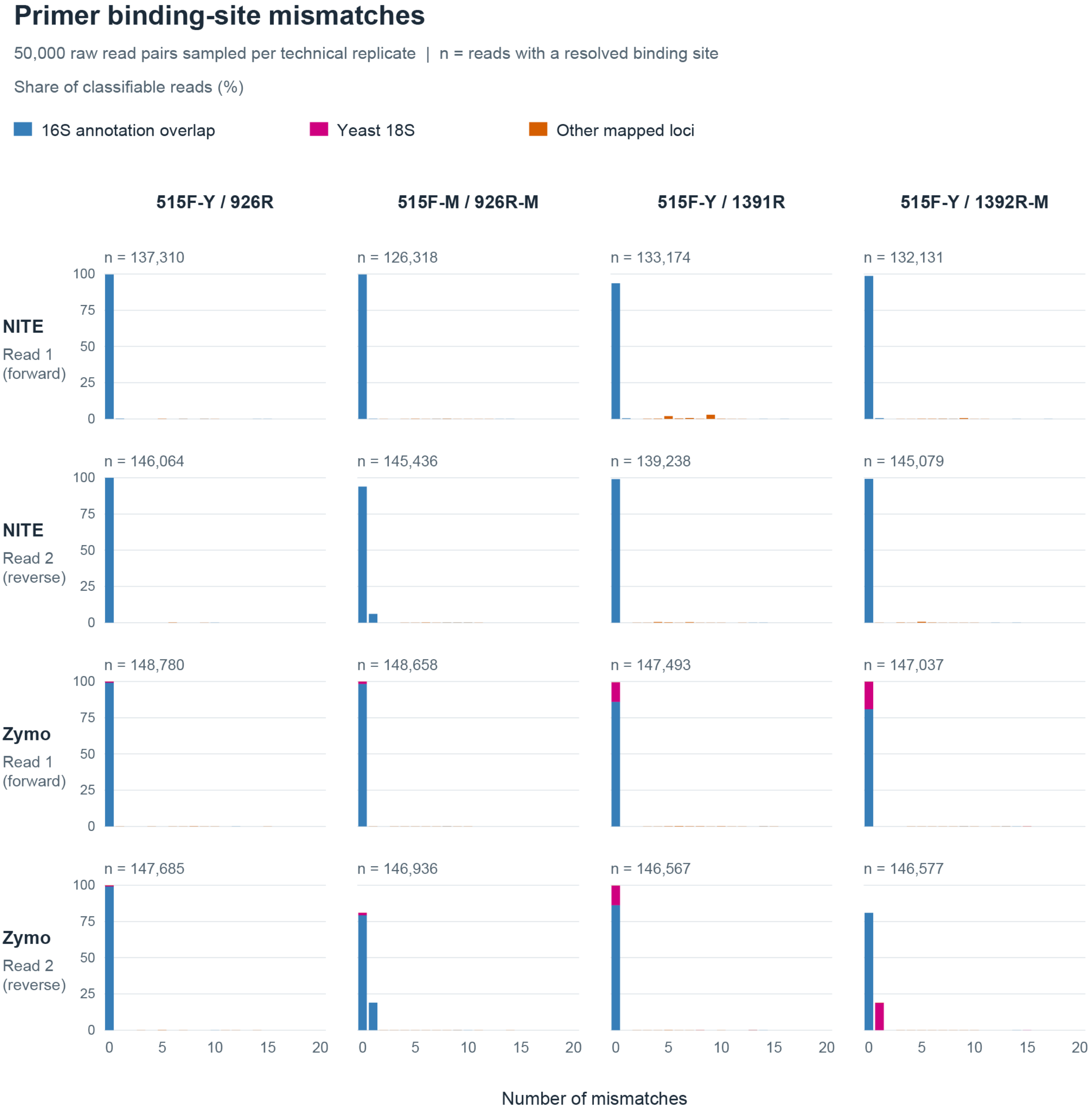


**Fig. S26** Primer binding-site mismatches in the NITE and Zymo mock communities. For each primer pair and mock community, 50,000 read pairs were randomly sampled from each technical replicate. Read 1 (forward) and Read 2 (reverse) sequences were aligned independently to the reference genomes of the corresponding mock-community members. For each read with a resolved binding site, mismatches were counted between the corresponding PCR primer and the reference sequence immediately upstream of the aligned read start in the read’s orientation. Reads were excluded if the binding site could not be resolved, including when equally ranked alignments disagreed on the binding-site sequence, species assignment, or overlap with a bacterial 16S rRNA gene annotation. Colors indicate overlap with a bacterial 16S rRNA gene annotation, a match to a yeast 18S rRNA gene reference (Zymo only), or other mapped loci. In each panel, proportions are calculated relative to the number of reads with resolved binding sites ($n$).

**Table S1**. Samples used for the experimental analysis of primer performance.

| Sample name | Sample type | Description | Source | DNA Extraction Protocol | DNA concentration (ng/uL) |
| --- | --- | --- | --- | --- | --- |
| Mock_NITE | Standard mock community | DNA mixture of 15 bacterial species | DNA-Mock-002; National Institute of Technology and Evaluation (NITE) | n.a. | 0.106 |
| Mock_Zymo | Standard mock community | DNA mixture of 8 bacterial species (and 2 yeast species) | Microbial Community DNA Standard D6305 (Zymo Research Corp., Irvine) | n.a. | 0.104 |
| Mouse_1 | Mouse feces | Feces of a mouse (control sample of Sample no. 4) | Sample ID D5-1; https://doi.org/10.1038/s41589-023-01272-y | QIAmpFast DNA Stool Mini Kit (QIAGEN, Hilden, Germany) | 0.108 |
| Mouse_2 | Mouse feces | Feces of a mouse inoculated with *Bifidobacterium bifidum* | Sample ID D5-6; https://doi.org/10.1038/s41589-023-01272-y | QIAmpFast DNA Stool Mini Kit (QIAGEN, Hilden, Germany) | 0.101 |
| Plant_Leaf | Plant | Leaf of *Rhododendron multiflorum* | Sample ID Leaf01 (collected on June 4, 2024, in Arayu jigoku, Miyagi prefecture, Japan; 38.82 ºN, 140.73 ºE); https://doi.org/10.64898/2026.09.25.754363 | Plant Tissue Reagent Kit ver. 1 (Kurabo Industries Ltd., Japan) | 0.105 |
| Plant_Root | Plant | Root of *Acer* sp. sampled in a cool-temperate forest | Sample ID R070_35_1 (38.79ºN, 140.74 ºE; 2023/06/06) | CTAB method; https://doi.org/10.3389/fevo.2022.959945 | 0.1005 |
| Soil_Forest | Soil | Cool-temperate forest soil | Sample ID KS_040_40 (38.79ºN, 140.74 ºE; 2023/06/06) | Beads beating & Extrap Soil DNA Kit Plus Ver.2 (BioDynamics Laboratory Inc., Tokyo) | 0.1075 |

| | | | | | |
|---|---|---|---|---|---|
| Soil_Soybean | Soil | Soybean (Glycine max) cropland soil | Sampled at the research field of Center for Ecological Research, Kyoto University, Otsu, Shiga Prefecture, Japan (34.97 ºN, 135.96 ºE; 2021/10/21) | CTAB method; https://doi.org/10.3389/fevo.2022.959945 | 0.122 |
| Water_Sea | Environmental water | Coastal seawater | Sampled in Nawama Beach (35.68 ºN, 136.03 ºE; 2026/06/17) | Filtration-based protocol: https://doi.org/10.1111/2041-210X.13204 https://doi.org/10.1002/edn3.406 | 0.1215 |
| Water_Paddy | Environmental water | Rice paddy water | Sampled at the research field of Graduate School of Agriculture, Kyoto University, Sakyo, Kyoto Prefecture, Japan (35.03 ºN, 135.78 ºE; 2026/06/05) | Filtration-based protocol: https://doi.org/10.1111/2041-210X.13204 https://doi.org/10.1002/edn3.406 | 0.108 |
